# Identification of Blood Flow Regulated Genes Using Zebrafish and Human Modeling Platforms

**DOI:** 10.64898/2026.12.15.774342

**Authors:** Jihui Lee, Astha Lamichhane, Javier Abello, Emily Luc, Melanie Holmgren, Paula Camacho, Sarah Colijn, Ying Yin, Audrey G. Head, Abhinav Shenoy, Pooneh Bagher, Joel D. Boerckel, Marina Venero Galanternik, Alex Francette, Shreya A. Raghavan, Amber N. Stratman

## Abstract

Endothelial cells (ECs) respond to blood flow by changing gene expression, but it is unclear which of these responses are core to flow and which depend on species or mechanical context. We compared EC-specific translating ribosome affinity purification sequencing (TRAP-seq) of zebrafish embryos with and without blood flow to RNA-seq of human umbilical vein ECs (HUVECs) exposed to continuous laminar or pulsatile flow in a flow chamber, or to shear stress, multi-axial strain, or both (shear+strain) in a bioreactor. In both species, flow was associated with vascular development programs and reduced EC proliferation. Flow-responsive genes overlapped between species, but about half of the overlapping genes changed in opposite directions. Nevertheless, 46 genes changed in the same direction in zebrafish and in HUVECs under laminar, pulsatile, and shear+strain conditions. This conserved core was enriched for EC migration, BMP/TGF-β signaling, and vascular development, and its response was confirmed by qRT-PCR for representative genes and largely reproduced in an independent zebrafish dataset with flow abolished by *tnnt2a* knockdown. In the bioreactor, strain and shear induced distinct programs, and genes shared by zebrafish and the flow chamber were reproduced more consistently under strain, alone or with shear, than under shear alone. Together, these findings distinguish a conserved core of EC flow-responsive genes from species- and context-dependent responses, provide a benchmark for evaluating *in vitro* flow models, and point to strain as a mechanical input worth incorporating into such models.

## Introduction

Vascular endothelial cells (ECs), the cellular layer lining the cardiovascular system, serve as a critical interface between circulating blood and surrounding tissues^1–4^. During development, homeostasis, and regeneration, ECs are exposed to a variety of biochemical and biomechanical stimuli that shape their form and function. Among these, the beating heart generates two major mechanical forces on ECs: fluid shear stress from flowing blood and cyclic multi-axial strain from pulsatile intraluminal pressure, which distends the vessel wall^5^. In tandem, these forces markedly influence EC phenotype by modulating gene expression^2,6,7^. This mechanotransduction process is a fundamental mechanism by which physical forces are converted into biochemical signals to regulate cellular behavior and tissue homeostasis^5,8^. The magnitude, pattern, and temporal characteristics of these forces serve as information-rich mechanical signals that ECs decode to coordinate their own cellular responses^6,8^ and influence neighboring mural cells, including smooth muscle cells and pericytes^9,10^.

*In vivo*, arterial ECs experience blood flow that is predominantly unidirectional but pulsatile in large vessels^11,12^. With each heartbeat, the magnitude of shear stress and strain on the EC wall rises and falls, while shear largely maintains its forward direction^5,11^. Across most of the vascular tree, unidirectional flow with high time-averaged wall shear stress aligns ECs with the direction of flow, restrains their proliferation, and favors an anti-inflammatory transcriptional state^8,13^. In contrast, regions of low or oscillatory (reversing) flow, where time-averaged shear stress is low, activate inflammatory pathways and reduce expression of the transcription factor *KLF2* (Krüppel-like factor 2), which promotes an athero-protective, anti-inflammatory endothelial phenotype^11–13^. These regions occur at branch points and curvatures and are predisposed to atherosclerotic lesion formation^11,13,14^. However, identifying which gene expression programs drive these functional changes and which mechanical forces (shear stress, strain, or combinations thereof) induce them has remained a challenge.

To enable easier prediction and molecular dissection of flow-regulated gene programs, perfusion of 2D (two-dimensional) or 3D EC cultures has become a widely adopted approach for modeling the effects of blood flow shear stress on the vasculature. *In vitro* systems have been engineered to recapitulate the oscillatory, pulsatile, and continuous flow patterns experienced by ECs along different regions of the vascular tree^15,16^. Consistent with observations *in vivo,* ECs cultured under continuous unidirectional flow elongate and align parallel to the direction of flow^3,17,18^, whereas ECs exposed to oscillatory or disturbed flow remain cobblestone-like and randomly oriented^19–21^. ECs can also orient more perpendicular to the flow direction under pulsatile flow^3^ or at high shear stress^20,22^.

However, ECs experience fluid shear stress on their luminal side, along with multi-axial strain on the basal side from flow-induced intraluminal pressure. Current *in vitro* systems that model flow do not readily consider this mechanical feature of the vessel wall that additionally strains ECs with each heartbeat, perpetuating a knowledge gap linked to mechanical input-specific mechanotransduction. We therefore adapted a recently developed bioreactor that applies shear stress and multi-axial strain, individually or in tandem, to EC monolayers on a deformable membrane (US Patent 12,522,795)^23^. This model allows us to tune flow rate and strain independently, so that gene regulatory programs linked to each force individually, or unique to their combination, can be assessed.

To anchor these *in vitro* models to an *in vivo* setting, we turned to the zebrafish model. Mechanical forces are not only modulators of adult vascular homeostasis but can also be instructive cues during development, directing EC specification, fate, and vascular morphogenesis^24,25^. The zebrafish has emerged as an excellent vertebrate model for studying blood flow-regulated mechanotransduction, offering advantages including small size, external and rapid development, and optical transparency that enable direct imaging of vascular development in response to blood flow changes over time^26^. As the heart starts beating, and before differentiation of smooth muscle along arteries, blood flow in the embryo is pulsatile, and each pressure pulse distends the elastic embryonic vessel wall^27^. In this setting, embryonic ECs experience both shear stress and circumferential strain^27^. As the vascular tree bifurcates and branches, small vessel diameters and lower flow velocities keep Reynolds numbers very low, so flow remains largely laminar throughout the embryo^28^. Vessels therefore predominantly experience differences in flow magnitude and pulsatility, rather than changes in flow regime or type during development. Vascular beds also receive flow at different times. For instance, the central arteries of the hindbrain sprout and connect to the circulation after blood flow has already been established, while the trunk axial vessels form either before or in tandem with the start of blood flow^26,29,30^. This difference in timing could make the brain vascular network more dependent on blood flow forces for formation and stabilization than the axial vascular network^29,31^.

Importantly, and a critical point for our work, zebrafish embryos lacking blood flow still form a body axis and an axial vascular network with grossly normal patterning, although some aspects of vascular development and remodeling are delayed or altered^32^. Arresting cardiac contraction therefore allows us to examine endothelial gene expression changes associated with the loss of blood flow-derived forces in embryos that remain viable without circulation. Many of the molecular mechanisms driving vessel formation are conserved across vertebrates, and zebrafish vessels show clear flow-responsive characteristics in line with other model systems^24,26,33^. For instance, *klf2* expression is flow-dependent in zebrafish as in mammals and is linked to mechanosensitive pathways involved in vascular stabilization, providing a readout for regions with altered blood flow^34,35^. Yet it remains unclear which endothelial gene programs are fundamental responses to blood flow across systems and which depend on species, vascular bed, or mechanical context. It is also not known whether these programs are driven *in vivo* by a single force or by the combined integration of shear stress, strain, and intraluminal pressure. These questions are difficult to address in animals because stopping cardiac contraction removes all of these forces at once. *In vitro* platforms can separate individual forces, but how well their responses reflect those *in vivo* has not been systematically tested.

To address this, we compare EC-specific translational profiles of zebrafish embryos with and without blood flow to transcriptional responses of HUVECs in two *in vitro* flow platforms. This design allows us to distinguish gene programs shared across systems from context-dependent ones and to separate the effects of individual forces from a global response to flow. We identify a core set of genes regulated in the same direction across species and platforms, whereas many other flow-responsive genes differ in direction between systems. These core genes are enriched for processes such as EC migration, BMP/TGF-β signaling, and vascular development, and include known targets of SMAD transcription factors. Their response is largely preserved in an independent dataset in which flow was abolished by *tnnt2a* knockdown. In the bioreactor, genes that respond to flow in the same direction in zebrafish and the flow chamber are also more likely to do so, especially when strain is applied. Together, these data define a conserved core of flow-responsive endothelial genes that can serve as an *in vivo*-anchored reference for evaluating *in vitro* flow models and suggest that strain contributes to *in vivo*-relevant endothelial responses.

## Methods

The data and protocols that support the findings of this study are available from the corresponding author upon reasonable request. RNA-Seq data is available at GSE358846.

### Zebrafish husbandry and transgenic lines

Zebrafish *(Danio rerio)* embryos were raised and maintained as described^36,37^. Zebrafish husbandry and research protocols were reviewed and approved by the Washington University Animal Care and Use Committee. All animal studies were carried out according to Washington University-approved protocols, in compliance with the *Guide for the Care and use of Laboratory Animals*.

Zebrafish transgenic lines—*Tg(fli1a:eGFP*)*^y1^; Tg(kdrl:mCherry-CAAX*)*^y171^*; *Tg(kdrl:mCherry*); *Tg(kdrl:rpl10a-3xHA-2a-eGFP)^y530^*—were previously published^30,38–41^. Sex is not determined until later larval/juvenile stages in the zebrafish; therefore, all embryos were used for experiments and pooled for analysis. All transgenes were bred to homozygosity before use in experiments.

### Pharmacological inhibition of blood flow in zebrafish

Blood flow was stopped by adding BDM (2,3-butanedione monoxime, a myosin ATPase inhibitor; Sigma-Aldrich, #B0753) beginning at 22 hours post fertilization (hpf) under the following conditions: 1) continuous treatment with 10 mM BDM until collection at 48 hpf; 2) continuous treatment with 20 mM BDM until collection at 48 hpf; and 3) transient treatment with 20 mM BDM for 6 hours at 22-28, 28-34 or 42-48 hpf. After the 22-28 and 28-34 hpf treatments, embryos were washed and allowed to recover in egg water until collection at 48 hpf; embryos treated at 42-48 hpf were collected at the end of treatment. For translating ribosome affinity purification (TRAP; see below), no flow embryos were treated continuously with 20 mM BDM from 22 hpf and collected at 48 hpf with untreated flow embryos.

To confirm that vascular phenotypes were not specific to BDM, cardiac contraction was also arrested with tricaine (ethyl 3-aminobenzoate methanesulfonate; #NDC: 50378-016-01, Syndel), an anesthetic that blocks voltage-gated sodium channels. Embryos (*Tg(kdrl:mCherry)*) were treated continuously with 0.025 % tricaine in egg water from 22 hpf until imaging at 48 hpf. Untreated embryos maintained in egg water served as the flow group.

Flow embryos were untreated siblings from the same clutches as the treated embryos, were maintained in egg water, and were imaged in parallel. Each reporter line and each treatment (BDM and tricaine) was analyzed with its own flow group. Cranial vascular area was expressed as a percentage of the mean of the corresponding flow group.

### Cell culture

Human umbilical vein endothelial cells (HUVECs, Lonza) were cultured in growth media of M199 (#11150059, Gibco), 20% fetal bovine serum (FBS, Gibco), 0.05 g heparin sodium salt (#H3393, Sigma-Aldrich), and 15 mg ECGS (#02-102, Sigma-Aldrich). Cells were cultured on gelatin-coated plates at 37°C, 5% CO2. HUVECs were used from passages 2-6.

### *In vitro* flow chamber assay

The flow assays were executed as previously described^3^. HUVECs were cultured in a flow chamber, a gelatin coated µ-Slide 0.4I Luer slide (#80176, ibidi USA Inc.) at 2.5 x 10^5^ cells per slide. The cells were incubated overnight under standard tissue culture conditions to allow attachment before the start of the flow. Cells were then exposed for 24 hours to unidirectional shear stress (15 dyn/cm^2^) delivered as either laminar flow, which was continuous or pulsatile flow, which cycled on and off at 1Hz (60 RPM), using a modified Flocel pump and controller software (#WPX1)^3^. No flow controls were seeded on identical slides and maintained without flow for the same duration. At the termination of the experiment, the cells were washed with PBS and used in subsequent experiments such as immunofluorescence staining or RNA isolation^42^.

### *In vitro* multi-modal bioreactor platform

A previously established bioreactor platform (Raghavan S, Crawford LZ, inventors; The Texas A&M University System, assignee; US Patent 12,522,795) was repurposed to apply varying mechanical inputs to HUVEC cells with single-platform rigor. Polydimethylsiloxane (PDMS) membranes were fabricated at a 10:1 ratio using previously established protocols^23,43^. To enhance HUVEC attachment, the cell seeding areas of the membranes were coated with 1 mg/mL of collagen I. HUVEC cells were seeded onto PDMS at a density of 100,000 cells/mL and allowed to adhere at 37°C for 24 hours. Cell attachment was confirmed via visual inspection using a cell culture microscope.

Bioreactor assembly and operation followed established protocols^23,43^. Briefly, cell-seeded membranes were placed into the bioreactor bottom. The bioreactor top was attached and secured to the bottom, with tubing connecting to recirculating nutrient medium, and a DC motor to operate the mechanical screw drive within the bioreactor. The fully assembled bioreactor was placed into a 37°C incubator and connected to an Arduino that ran preprogrammed code with the following parameters: 4 dyn/cm^2^ (0.4 Pa) shear stress only at 12 rpm (shear stress only condition; shear), 15% cyclic strain at 12 rpm (cyclic multi-axial strain only condition; strain), and 0.4 Pa shear stress and 15% cyclic strain at 12 rpm (combined shear stress and cyclic strain condition; shear+strain). In parallel, cell-seeded membranes were also maintained as no flow controls within a cell culture dish. Cells were incubated for 24 hours either as no flow controls or exposed to mechanical inputs of shear, strain, or shear+strain in combination, and then collected for downstream analysis.

### RNA Extraction and qRT-PCR Analysis

Zebrafish embryos or HUVECs were lysed and purified with Total RNA Mini Kit (#IB47302, IBI Scientific). cDNA was synthesized with SuperScript™ IV VILO™ Master Mix (#11766050, Invitrogen) according to the manufacturer’s protocol. Quantitative PCR was performed on a 96-well QuantStudio3 Real-Time PCR System (Applied Biosystems). For TaqMan-based quantification, the following FAM-labeled TaqMan Gene Expression Assays (FAM; #4331182, ThermoFisher Scientific) were used: *klf2a* (zebrafish, Dr03138415_g1), *rpl19* (zebrafish, Dr03152323_g1), *KLF2* (human, Hs00360439), *CXCL12* (human, Hs03676656), *GAPDH* (human, Hs99999905_m1), with TaqMan Fast Advanced Master Mix (#4444557, Applied Biosystems). Remaining targets (*PALD1*, *FARSB*, *TMEM97*, *CH25H, SMAD7, PTPRB, SLCO2A1, TRIB3, PHGDH*, and *PSAT1*) were quantified by SYBR Green-based detection using PowerTrack SYBR Green Master Mix (#A46109, Applied Biosystems) with custom-designed primers. The primers used were as follows:

*GAPDH*, 5’-GGCATGGACTGTGGTCATGAG-3’ and 5’-TGCACCACCAACTGCTTAGC-3’; *PALD1*, 5’-CTCTTCAACGCGTACCTCCA-3’ and 5’-TAGATGCCAGCCTTCGATGC-3’; *FARSB*, 5’-TCGTCCTTTCAATGCCTCCC-3’ and 5’-TCAGCAGCTTCGACCGTAAA-3’; *TMEM97*, 5’-AACCTGCTGAAGTGGTATGCT-3’ and 5’-CACTTGCAGCTTCCTTTGAGG-3’; *CH25H*, 5’-GTGGTCAACATCTGGCTTTC-3’ and 5’-GCGAAGTTGCAGTTAAAGTG-3’; *PTPRB*, 5’-TCTTCCCGACAAGTGGTTGTGG-3’ and 5’-AGCCAGGAAACGCTGAGGTAGT-3’; *SLCO2A1*, 5’-TCAAGAGGCTCCCTGGTGGATT-3’ and 5’-CAGCAATGACGGAGGAGAAGGT-3’; *PHGDH*, 5’-CTTACCAGTGCCTTCTCTCCAC-3’ and 5’-GCTTAGGCAGTTCCCAGCATTC-3’; *PSAT1*, 5’-ACTTCCTGTCCAAGCCAGTGGA-3’ and 5’-CTGCACCTTGTATTCCAGGACC-3’; *TRIB3*, 5’ AAGCGGTTGGAGTTGGATGA-3’ and 5’-CACGATCTGGAGCAGTAGGTG-3’; *SMAD7*, 5’-GGACAGCTCAATTCGGACAAC-3’ and 5’-GTACACCCACACACCATCCAC-3’; *rpl19*, 5’-ACCACCAGCCATGAGTATGC-3’ and 5’-CGTTGGTTTCGTTTGGGTCC-3’; *pald1a*, 5’-TTTTCCCTGCGATGCTGTCA-3’ and 5’-TTGTTATGGATGCCGAGCGT-3’; *farsb*, 5’-TATAAGCCGTGAGCAGGGAG-3’ and 5’-CGAGGAGCTTCCATCTTGTC-3’; tmem97, 5’-GCGTGGTTCAAGTCGTTTGT-3’ and 5’-TTTGCAGCCACCCTTCAGA-3’; *ch25h*, 5’-GCTTCTGCCTGCCTTTTGTC-3’ and 5’-GGTTGTAGAGGGAGAGTGCG-3’; *smad7*, 5’-ATGGGGTTTTCAGATTCGCTG-3’ and 5’-GACTCTTGTTTTCGGAGGCG-3’; *ptprb*, 5’-ATGGTACAAACCGAGTGTCAGT-3’ and 5’-GGTACAACACAAACCCTGCTC-3’; *slco2a1*, 5’-CAGCCTTCTCATTGGTGCCT-3’ and 5’-AGCTACATCTTGTGTGGGGC-3’; *cxcl12b*, 5’-GCCCAGAGACTGACGCAAA-3’ and 5’-TGGTCTTTGGGTTGATGCAGA-3’; *trib3*, 5’-CACCGATCAGCAGAGAACAAAG-3’ and 5’-TGTCAGCAGCTTTTCCTGAGT-3’; *phgdh*, 5’-TGCCAGCACAAAAGAAGCAC-3’ and 5’-CTGAGCATTCACAGCTCCCA-3’; *psat1*, 5’-ACTCCCACAGTCGGTTTTACT-3’ and 5’-TGACCAGAACCTCCACCTTG-3’For the quantification of mRNA levels, the 2^^-ΔΔCT^ method was used. mRNA levels were normalized to *rpl19* (zebrafish) or *GAPDH* (human).

### Translational Ribosomal Affinity Purification (TRAP) method

Zebrafish embryos (*Tg(kdrl:rpl10a-3xHA-2a-eGFP)^y530^)* were treated with 20 mM of BDM (#B0753, Sigma-Aldrich) at 22 hpf and collected for translational ribosomal affinity purification (TRAP) at 48 hpf. Embryos (approximately 2000 embryos per condition) were dechorionated with pronase (#10165921001, Roche). Then the embryos were treated with deyolking buffer (55 mM NaCl, 1.9 mM KCl, 1.25 mM NaHCO3) containing protease inhibitor (#P8340, Sigma-Aldrich) and washed with a deyolking wash buffer (10 mM Tris-HCl [pH 8.5], 110 mM NaCl, 3.5 mM KCl, 2.7 mM CaCl2) to remove excess protein. Dechorionated and deyolked embryos were dounce homogenized in homogenization buffer (50 mM Tris-HCl [pH7.4], 100 mM KCl, 12 mM MgCl2, 1% NP-40) containing 1 mM DTT (#646563, Sigma-Aldrich), 200 U/mL RNasin (#N2111, Promega), 100 µg/mL cycloheximide (#7698, Sigma-Aldrich), 1 mg/mL heparin (#H3393, Sigma-Aldrich), and protease inhibitors. Homogenates were incubated with Dynabeads Protein G (#10007D, Invitrogen) coated with 3 µg of HA-Tag monoclonal antibody (#26183, ThermoFisher Scientific) at 4°C overnight to capture tagged ribosomes. Unbound materials were washed off using high salt homogenization buffer (50 mM Tris pH 7.4, 300 mM KCl, 12 mM MgCl2, 1% NP-40, 1 mM DTT, protease inhibitors, 200 U/mL RNAsin, 100 µg/mL cycloheximide, 1 mg/mL heparin). The ribosomal-bound mRNA was extracted using Total RNA Mini Kit (#IB47302, IBI Scientific) and analyzed by RNA sequencing or qRT-PCR^41,42^.

### RNA-Seq analysis

Total RNA integrity was determined using Agilent Bioanalyzer or 4200 Tapestation. Library preparation was performed with an average of 60-100 ng of total RNA with a Bioanalyzer RIN score greater than 8.0. ds-cDNA was prepared using the SMARTer Ultra Low RNA kit for Illumina Sequencing (Takara-Clontech) per the manufacturer’s protocol. cDNA was fragmented using a Covaris E220 sonicator using peak incident power 18, duty factor 20%, cycles per burst 50 for 120 seconds. cDNA was blunt ended, had an A base added to the 3’ ends, for ligation of Illumina sequencing adapters to the ends. Ligated fragments were then amplified for 12-15 cycles using primers incorporating unique dual index tags. Fragments were sequenced on an Illumina NovaSeq X Plus using paired end reads extending 150 bases.

Base-calls and demultiplexing were performed with Illumina’s bcl2fastq software with a maximum of one mismatch in the indexing read. RNA-seq reads were then aligned to the Ensembl release 101 primary assembly with STAR version 2.7.9a1. Gene counts were derived from the number of uniquely aligned unambiguous reads by Subread:featureCount version 2.0.32. Isoform expressions of known Ensembl transcripts were quantified with Salmon version 1.5.23. Sequencing performance was assessed for the total number of aligned reads, total number of uniquely aligned reads, and features detected. The ribosomal fraction, known junction saturation, and read distribution over known gene models were quantified with RSeQC version 4.04.

Differentially Expressed Gene (DEG) analysis^44^, GO biological process enrichment (GOBP) and gene set enrichment analysis (GSEA)^45^ analysis were performed using iDEP (integrated Differential Expression and Pathway analysis, version 2.5; https://bioinformatics.sdstate.edu/idep/)^46^. Gene set databases used in iDEP included GO Biological Process^47^, ZFIN-curated gene sets^48^, and Phenotype.GeneRIF^49^.

### Ortholog identification and gene list comparison of HUVEC RNA-seq and zebrafish TRAP-seq datasets

To identify cross-species conserved flow-responsive genes, human-zebrafish ortholog pairs were obtained from Ensembl BioMart (Ensembl Genes release 116; GRCh38.p14 for human and GRCz11 for zebrafish; https://www.ensembl.org/biomart/martview^50,51^), including the homology type of each pair. Zebrafish and human genes were matched by Ensembl gene ID. To account for the teleost-specific genome duplication, one-to-one and one-to-many orthologs were retained; many-to-many orthologs and zebrafish genes assigned to more than one human gene were excluded to avoid ambiguous or duplicated assignments. Ensembl’s orthology confidence flag was not used as a filter, because it would have excluded 21% (2021 of 9784) of one-to-one orthologs. When a human gene had more than one zebrafish ortholog, the ortholog with the lowest FDR value in the zebrafish dataset was used.

For all comparisons, DEGs were defined as genes with a fold change (FC) of at least 1.5 in either direction (|log2FC|≥0.585) and a false discovery rate (FDR) <0.05 in each dataset. Zebrafish DEGs mapped to human orthologs were compared with (1) HUVEC DEGs under laminar flow, pulsatile flow, or both in flow chamber (each vs no flow) and (2) HUVEC DEGs under shear+strain, shear, or strain in the bioreactor (each vs no flow). Upregulated and downregulated genes were analyzed separately. Genes changed in the same direction in zebrafish and in both laminar and pulsatile flow were defined as zebrafish-laminar/pulsatile shared genes, and genes changed in the same direction in zebrafish and shear+strain as zebrafish-shear+strain shared genes. The conserved flow-responsive core was defined as genes present in both sets, that is, changed in the same direction in zebrafish, laminar, pulsatile, and shear+strain conditions.

Enrichment of overlaps was assessed with a one-sided hypergeometric test, separately for same-direction and opposite-direction overlaps. Both gene sets were restricted to the background before testing. Fold enrichment was calculated as observed/expected overlap (n x K/N; N, the number of background genes; K, the number of HUVEC DEGs in the tested direction; n, number of zebrafish DEGs in the background in the tested direction). The background was defined as genes tested in all datasets included in each comparison (N=8062 for zebrafish vs laminar and pulsatile flow; 8279 for zebrafish vs shear+strain, shear, or strain; 7975 for the core analysis). To test whether zebrafish-laminar/pulsatile shared genes were also regulated in the bioreactor (shear+strain, shear, or strain), n was the number of zebrafish-laminar/pulsatile shared genes in the core background. Overlap regardless of direction was tested in the same way, using DEGs in either direction; for the four-way comparison, K was the number of genes that were DEGs under laminar, pulsatile, and shear+strain conditions. Data processing, set intersection and hypergeometric tests were performed in Python (v3.13) using pandas (v3.0.5)^52^ and SciPy (v1.18.1)^53^. GO biological process enrichment analysis of zebrafish-laminar/pulsatile shared, zebrafish-shear+strain shared and conserved flow-responsive core gene sets was performed with the enrichGO function of clusterProfiler (v4.20.0)^54^ using gene symbols and org.Hs.eg.db annotation (v3.23.1; Bioconductor) in R (v4.6.0)^55^, with the background gene sets described above as the universe. Default term size limits (10-500 genes) were applied, and redundant terms were not removed. Terms with a Benjamini-Hochberg^56^ FDR<0.05 were considered significant. For Figure 5H, the five terms with the lowest FDR in each gene set were combined, and each term was plotted for the gene sets in which it reached FDR<0.05.

Transcription factor target and Hallmark gene set enrichment of the upregulated and downregulated core genes was assessed separately with Enrichr^57^ using the TRRUST Transcription Factors 2019^58^ and MSigDB Hallmark 2020^59^ libraries and the default Enrichr background. Terms with a Benjamini-Hochberg FDR<0.05 were considered significant.

### Zebrafish HCR RNA-FISH

All hybridization chain reaction RNA fluorescence in situ hybridization (HCR RNA-FISH) reagents were obtained from Molecular Instruments, and HCR-FISH was performed as previously described^42,60^. Wild-type (WT) zebrafish embryos were treated with 20 mM BDM from 22 to 48 hpf (26 hours). All samples were fixed at 48 hpf in ice-cold 4% paraformaldehyde for 3 hours at room temperature. Fixed embryos were dehydrated through a graded methanol/PBST (phosphate-buffered saline with Tween20) series and stored in 100% methanol at −20°C overnight. After rehydration, embryos were permeabilized with proteinase K (10 µg/mL) for 5 minutes at room temperature, post-fixed in 4% paraformaldehyde for 20 minutes, and washed with PBST. Probe hybridization was carried out using a *kdrl* (kinase insert domain receptor like)-specific probe set at a final concentration of 15 µmol/L in hybridization buffer at 37°C for 24 hours. Excess probe was removed by washing with probe wash buffer at 37°C, after which signal amplification was performed by overnight incubation with snap-cooled paired hairpins (H1/H2) at a final concentration of 45 nmol/L each in the dark at room temperature, followed by washes with 5x SSCT (saline-sodium citrate with Tween 20). Embryos were imaged on a W1 spinning disk confocal microscope with a 20x objective. *kdrl* HCR signal intensity was measured in Fiji^61^ by measuring the intensity in the cranial vessels, DLAV (dorsal longitudinal anastomotic vessel), and ISVs (intersegmental vessels), and dividing it by the analyzed vessel area. Values were expressed relative to the mean of the no flow group.

### Zebrafish Whole Mount Staining

Embryos (*Tg(kdrl:mCherry-CAAX*)*^y171^*) were treated with BDM, fixed, dehydrated, rehydrated, permeabilized with proteinase K, and post-fixed exactly as described for HCR RNA-FISH. Following post-fixation, embryos were blocked with 5% goat serum/1%BSA/PBST for 1 hour at room temperature and incubated overnight at 4°C with anti-phospho-Histone H3 (pSer10; 1:200; #H0412, Sigma-Aldrich). Embryos were washed 5x for 15 minutes with PBST at room temperature with gentle shaking, incubated for 2 hours at room temperature with goat anti-rabbit IgG (H+L) highly cross-adsorbed secondary antibody, Alexa Fluor 488 (1:500; #A11034, Invitrogen), and washed as above. Nuclei were counterstained with Hoechst 34580 (1:2000; #H21486, Invitrogen) for 1 hour at room temperature, followed by PBST washes. Embryos were mounted in 1% low-melting agarose and imaged on a W1 spinning disk confocal microscope (20x objective), and subsequent image analysis was performed using Fiji^6^^1^.

### Immunofluorescence Staining for HUVECs

For immunofluorescence staining of flow assays, cells in slides were fixed in 4% paraformaldehyde (PFA) for 10 minutes. Fixed cells were washed 3 times using PBS and then permeabilized with 0.1% TritonX-100 for 5 minutes. The slides were then blocked (3% BSA with 0.1% Triton X-100 in PBS) for 1h at room temperature. Primary antibody incubation was performed overnight at 4°C with anti-human Ki-67 (#A20018, ABclonal) and goat anti-Rabbit IgG (H+L) highly cross-adsorbed secondary antibody, Alexa Fluor 488 (#A11034, Invitrogen), for 1 hour at room temperature. Nuclei were counterstained with Hoechst 34580 (#H21486, Invitrogen) for 15 minutes at room temperature. The slides were imaged by a W1 spinning disk confocal microscope (20x objective). In each experiment, at least 25 non-overlapping fields (approximately 300 cells per field) were imaged per condition, and more than 5000 cells per condition were counted to calculate the percentages of Ki-67-positive cells. Image analysis was performed in Fiji^61^.

### Reanalysis of published zebrafish scRNA-seq dataset

Raw Cell Ranger count matrices were obtained from GSE275308^62^ for 2 dpf (days post fertilization) *Tg(flk:GFP)* WT and *ldlr^-/-^* embryos injected with control morpholino (flow), or a morpholino against *tnnt2a* (troponin T type 2a, cardiac) at 0.4 ng (reduced flow) or 2 ng (static). In this dataset, GFP+ ECs and GFP- non-ECs were sorted from pooled embryos (approximately 200 per condition), with one pooled sample per condition. Barcodes with ≥500 unique molecular identifiers (UMIs), ≥250 detected genes, and <20% mitochondrial reads were retained as cells. Data were analyzed in Python (v3.13) using Scanpy (v1.13.0)^63^ and SciPy (v1.18.1)^53^. Counts were library-size normalized and log-transformed. Then, 2000 highly variable genes were selected per sample, and cells were clustered with the Leiden algorithm (resolution 0.8)^64^ on 30 principal components. Because sort origin was not available in the deposited matrices, ECs were identified as clusters with high expression of established endothelial marker genes: *kdrl*, *cdh5* (cadherin 5), *fli1a* (Fli-1 proto-oncogene, ETS transcription factor a), *tie1* (tyrosine kinase with immunoglobulin-like and EGF-like domains 1), *sox7* (SRY-box transcription factor 7), and *egfl7* (EGF-like domain multiple 7) (1246-1682 ECs per flow or static sample). For each sample, EC UMI counts were summed (pseudobulk) and converted to counts per million (CPM), and log2FC were calculated within each genotype as log2[(CPM_flow+1)/(CPM_static+1)]. Reduced-flow samples were included in clustering and in the calculation of mean EC CPM but were not used for flow versus static comparisons. Zebrafish orthologs of the conserved flow-responsive core genes were matched by Ensembl gene ID, and genes with a mean EC CPM≥10 across all six samples were considered expressed. Directional concordance with TRAP-seq was tested with a one-sided binomial (sign) test against an expected proportion of 0.5.

Concordance was also compared with that of random gene sets matched for expression level (20 quantile bins of mean EC CPM; 2000 permutations), using the difference in mean log2FC between core upregulated and downregulated genes. As a negative control, log2FC values of expressed genes that were unchanged in TRAP-seq (FDR>0.05 and |log2FC|<0.3) were compared with those of core upregulated and downregulated genes using two-sided Mann-Whitney U tests. Robustness was assessed with alternative expression thresholds, stricter cell filters, and a stricter EC definition (*kdrl* and *cdh5* both detected) (**Supplementary Table 5**).

### Statistics

Statistical analyses were performed using GraphPad Prism 11 (GraphPad Software Inc.). Data normality was assessed using the D’Agostino-Pearson test, or the Shapiro-Wilk test when any group had n<8. Data with normal distribution were analyzed using two-tailed Student’s t-tests for two groups and ordinary one-way ANOVA for more than two groups. When the omnibus ANOVA *P* value was significant, *post hoc* multiple comparison tests were performed as appropriate: Tukey’s test to compare every mean with every other mean and Dunnett’s test to compare a control mean with the other means. When group variances differed (F test for two groups or Brown-Forsythe test for more than two groups, *P*<0.05), Welch’s t-test or Brown-Forsythe and Welch ANOVA followed by Dunnett’s T3 multiple comparisons test was used, respectively. Data that were not normally distributed, or that showed no variance in a group, were analyzed using the two-tailed Mann-Whitney U test for two groups or the Kruskal-Wallis test followed by Dunn’s multiple comparisons test for more than two groups. Statistical significance was defined as *P<*0.05, indicated with asterisks *, **, ***, and **** representing *P*-values less than 0.05, 0.01, 0.001, and 0.0001, respectively. Statistical analyses, *post hoc* tests, and *P*-values are all described in figure legends.

## Results

### Blood flow inhibition induces magnitude- and time-dependent vascular defects in zebrafish

In zebrafish, cardiac contraction begins at approximately 22 hours post fertilization (hpf), and circulation is established shortly thereafter at approximately 24 hpf^65,66^. To outline phenotypes associated with blood flow inhibition during development in our setting, embryos were treated with 10 or 20 mM 2,3-butanedione monoxime (BDM) to pharmacologically inhibit cardiac muscle contraction^67^. Treatment was started at 22 hpf, when some embryos showed no heartbeat while others had recently started slow initial contractions. Continuous treatment with 20 mM BDM from 22 to 48 hpf completely arrested cardiac contraction and abolished blood flow, whereas embryos treated with 10 mM BDM retained a slower heartbeat. We additionally treated embryos with 20 mM BDM across discrete 6-hour developmental windows (22-28 hpf, 28-34 hpf, or 42-48 hpf) to assess the temporal sensitivity of vascular development to blood flow inhibition (**Figure 1A**). Continuous treatment with 20 mM BDM from 22 to 48 hpf caused reduced pigmentation and caused systemic edema in embryos by 48 hpf (**Figure S1A**). In contrast, embryos exposed to 10 mM BDM or to the transient 20 mM BDM temporal treatments showed reduced pigmentation but relatively preserved gross morphology, though some cardiac edema persisted (**Figure S1A**).

**Figure 1.**
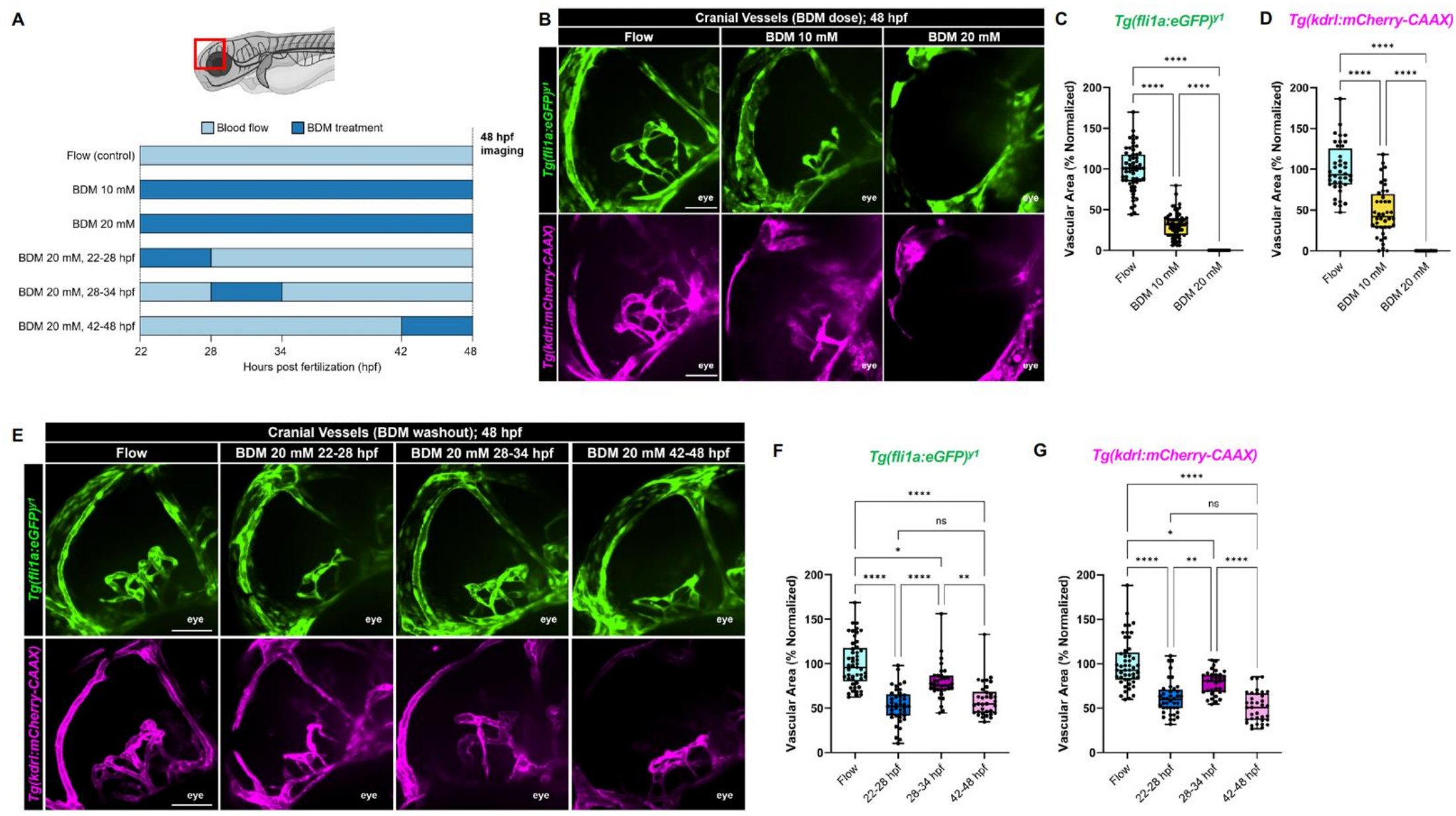
Flow inhibition induces dose- and time-dependent loss of cranial vascular area in zebrafish embryos. **(A)** Experimental timeline for manipulation of blood flow by BDM in zebrafish embryos. Embryos were maintained under standard flow conditions (blood flow; light blue) or treated with 10 mM or 20 mM BDM (BDM treatment; dark blue) to reduce blood flow. For continuous treatment groups, embryos were treated with BDM from 22 to 48 hpf. For washout groups, embryos were exposed to 20 mM BDM during the indicated developmental windows (22-28, 28-34, or 42-48 hpf) and, where applicable, returned to egg water for the remaining period before imaging. All embryos were imaged at 48 hpf. **(B)** Representative confocal images of cranial vasculature at 48 hpf in flow embryos and in embryos treated continuously with 10 mM or 20 mM BDM in *Tg(fli1a:eGFP)^y1^* (green) and *Tg(kdrl:mCherry-CAAX*)*^y171^* (magenta) lines. Scale bar=50 µm. **(C-D)** Quantification of cranial vascular area under flow, BDM 10 mM, and BDM 20 mM in *Tg(fli1a:eGFP)^y1^* (C; flow, n=60; BDM 10 mM, n=60; BDM 20 mM, n=40) and *Tg(kdrl:mCherry-CAAX*)*^y171^*(D; flow, n=40; BDM 10 mM, n=40; BDM 20 mM, n=30) lines. Vascular area is expressed as a percentage of the mean value of the flow group in each panel (set to 100%). **(E)** Representative confocal images of cranial vasculature in *Tg(fli1a:eGFP)^y1^* (green) and *Tg(kdrl:mCherry-CAAX*)*^y171^* (magenta) at 48 hpf. Embryos were maintained under flow conditions or treated with 20 mM BDM during the indicated intervals (22-28, 28-34, or 42-48 hpf), followed by BDM washout. Scale bar=50 µm. **(F-G)** Quantification of cranial vascular area in *Tg(fli1a:eGFP)^y1^* embryos (F; flow, n=40; 22-28 hpf, n=40; 28-34 hpf, n=34; 42-48 hpf, n=35) and *Tg(kdrl:mCherry-CAAX*)*^y171^* embryos (G; flow, n=49; 22-28 hpf, n=41; 28-34 hpf, n=35; 42-48 hpf, n=34), expressed as a percentage of the mean value of the flow group in each panel. In each panel, the flow group consisted of untreated sibling embryos from the same clutches as the treated embryos. In C, D, F and G, each dot represents an individual zebrafish. Data are presented as box plots showing the median and interquartile range, with whiskers indicating the minimum and maximum. Statistical analyses were performed using the Kruskal-Wallis test with Dunn’s multiple comparisons test (C, D, F, and G). \**P*<0.05*, **P*<0.01, *\*\*\*\*P*<0.0001; ns, *P*>0.05.

We next examined vascular architecture to assess the functional impact of impaired blood flow on developing vascular beds. We analyzed both the *Tg(fli1a:eGFP)^y1^* and *Tg(kdrl:mCherry-CAAX)^y171^* endothelial reporter lines independently to ensure we were not biased by a single transgenic line. Cranial vascular area was decreased in both reporter lines in a BDM concentration-dependent manner. Treatment with 10 mM BDM reduced cranial vascular area to approximately 31% and 48% of flow values in *Tg(fli1a:eGFP*)*^y1^* and *Tg(kdrl:mCherry-CAAX*)*^y171^* embryos, respectively, whereas continuous treatment with 20 mM BDM nearly eliminated a detectable cranial vascular network in both lines (**Figure 1B-D**). The increased inhibition in cranial vascular area between 10 and 20 mM BDM suggests that expansion of the cranial vascular network, which is formed by angiogenic sprouting after blood flow is initiated, is highly sensitive to the extent of BDM-mediated blood flow inhibition. To determine whether this cranial phenotype was specific to BDM, we arrested cardiac contraction with tricaine (0.025 %), a voltage-gated sodium channel blocker, over the same interval (22-48 hpf). Tricaine-treated *Tg(kdrl:mCherry)* embryos likewise showed a near-complete loss of cranial vascular expansion (**Figure S1B**), suggesting that the cranial vascular defects reflect loss of blood flow rather than a BDM-specific effect.

Comparatively, the trunk vasculature was less affected. Both BDM concentrations significantly reduced mean dorsal aorta (DA) diameter to approximately 41-43% and 53-57% of control values in both reporter lines (likely due to the loss of intraluminal pressure); however, a morphologically discernible DA remained after treatment with 20 mM BDM (**Figure S1C-E**). In contrast to the cranial vasculature, structurally, the vessels of the zebrafish trunk completed their formation. Altogether, these results reveal regional differences in the vascular response to blood flow inhibition, with cranial vessel expansion showing a more graded concentration-dependent response than the trunk axial vasculature and intersegmental vessels (ISVs).

To assess temporal sensitivity to flow loss, embryos were treated with 20 mM BDM during 22-28, 28-34, or 42-48 hpf and analyzed at 48 hpf (**Figure 1A**). Cranial vascular area was reduced in all three windows, but the magnitude depended on timing (**Figure 1E-G**). Treatment during 22-28 hpf and 42-48 hpf reduced cranial vascular area to approximately 53-62% and 51-59% of flow values, respectively, whereas treatment during 28-34 hpf only reduced it to approximately 79%. The 22-28 hpf group had a longer recovery period (20 hours) than the 28-34 hpf group (14 hours) yet showed more severe defects. Thus, flow during 22-28 hpf appears to be particularly important for subsequent cranial vascular development, whereas flow during 28-34 hpf seems more dispensable. Embryos treated during 42-48 hpf were analyzed without recovery, so their reduction may reflect the acute effects of flow arrest rather than a developmental requirement. Interestingly, no single 6-hour window reproduced the severe phenotype caused by continuous BDM exposure from 22 to 48 hpf, suggesting that this phenotype reflects the cumulative duration of flow loss rather than a single critical window.

The axial vasculature exhibited a distinct temporal profile. BDM exposure during the earliest treatment window (22-28 hpf) caused the greatest reduction in DA diameter, decreasing it to approximately 68-74% of flow controls in both reporter lines (**Figure S1F-H**). In contrast, BDM treatment during the 28-34 hpf and 42-48 hpf intervals produced modest but significant reductions, with DA diameter remaining at approximately 80-89% of those of flow controls. The heightened sensitivity of the DA to reduced flow during the earliest window coincides with the onset of circulation, suggesting that early flow is particularly important for establishing DA caliber. Notably, treatment during the 42-48 hpf interval reduced cranial vascular area to approximately 51-59% of flow controls, whereas DA diameter was comparatively preserved at approximately 85-89% of flow controls (**Figure 1E-G & Figure S1F-H**). Because both cranial and trunk vascular beds experienced the same treatment interval and were analyzed at the same developmental stage, these findings further suggest that the cranial vasculature is more sensitive than the axial vasculature to BDM-mediated blood flow inhibition, at least during the 42-48 hpf window.

While vascular area and vessel diameter are distinct measures and their relative reductions cannot be compared directly, these regional differences are consistent with previous quantitative work in embryos lacking blood flow. In these prior studies, vessels still sprout, and the stereotypic trunk vascular pattern is largely preserved^32,68^. However, vascular area and EC numbers are reduced in the cerebral vasculature, with an associated modest defect in cell number for the trunk vessels as well^32^. The greater sensitivity of cranial vessels is consistent with the dependence of brain vascular network formation and remodeling on blood flow^29,31^. Vascular area measurements do not distinguish between vessel loss and reduced connectivity or lumenization, suggesting that some of the loss of cranial vessel area with continuous 20 mM BDM may additionally reflect compromised lumen preservation or systemic effects of prolonged cardiac arrest.

### Blood flow is associated with an endothelial transcriptional program linked to vascular development in ECs *in vivo* and *in vitro*

To investigate how blood flow is associated with EC gene regulation *in vivo*, we performed EC-specific translating ribosome affinity purification (TRAP)^41^ followed by RNA sequencing (RNA-seq) using *Tg(kdrl:rpl10a-3xHA-2a-eGFP)^y530^* zebrafish embryos (AngioTag embryos) at 48 hpf (**Figure 2A**). This approach isolates ribosome-associated actively translating mRNAs from ECs in their native tissue environment, providing a snapshot of the EC-specific translational response to altered hemodynamic conditions. Embryos were exposed to flow or to 20 mM BDM to suppress cardiac contraction and blood flow. Three pooled biological replicates were analyzed per condition, with approximately 2000 embryos used for each pooled replicate. Following RNA-seq, principal component analysis (PCA) demonstrated clear separation of flow and no flow groups along PC1, which explained 42% of total variance, indicating that blood flow is associated with distinct translational states in ECs (**Figure 2B**). Differential expression analysis (|log2FC|≥0.585, FDR<0.05) identified 488 flow-upregulated and 492 flow-downregulated differentially expressed genes (DEGs) (**Figure 2C**). Comparison of average expression between conditions showed broadly similar expression profiles, with flow-upregulated and flow-downregulated DEGs distributed across a range of expression levels (**Figure S2A**).

**Figure 2.**
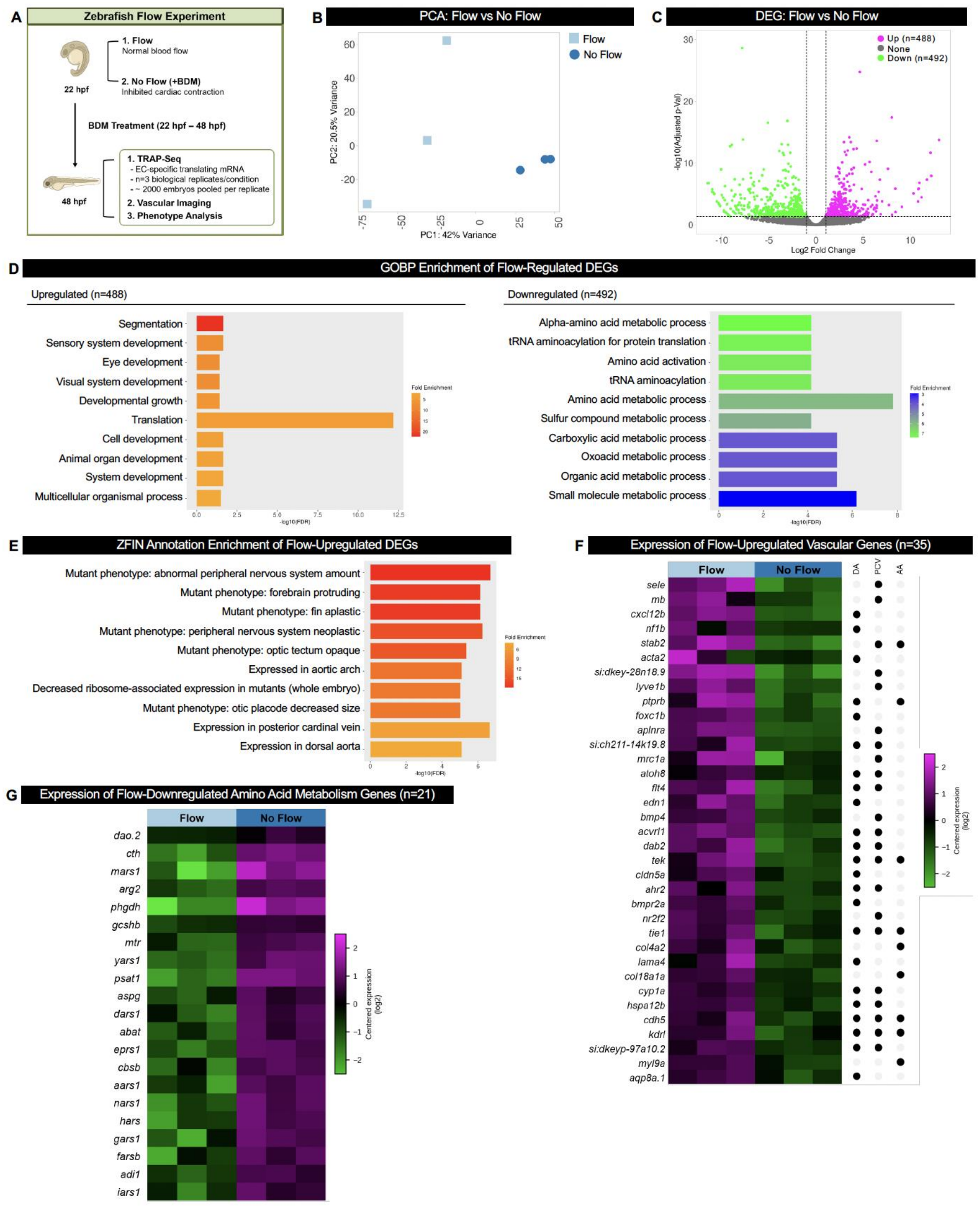
EC-specific TRAP-seq identifies a flow-associated vascular and amino acid metabolism gene programs in zebrafish. **(A)** Schematic of the zebrafish flow experiment. Zebrafish embryos were treated with 20 mM BDM from 22 to 48 hpf to inhibit cardiac muscle contraction and abolish blood flow (no flow controls). Untreated age-matched embryos with normal blood flow were used as the experimental flow condition. At 48 hpf, EC-specific ribosome-associated transcripts were isolated by TRAP method using the *Tg(kdrl:rpl10a-3xHA-2a-eGFP)^y530^* (AngioTag) transgenic line, followed by RNA sequencing (n=3 per condition). Vascular imaging and phenotype analyses were performed in parallel. **(B)** PCA of TRAP-seq data. **(C)** Volcano plot of flow vs no flow. Magenta and green indicate upregulated (n=488) and downregulated (n=492) DEGs, and gray indicates non-significant genes. Dashed lines mark the DEG cutoffs (|log2FC|≥0.585 and FDR<0.05). **(D)** GOBP enrichment analysis of flow-upregulated DEGs (left) and flow-downregulated DEGs (right) using iDEP, with genes detected in the dataset as the background. The 10 terms with the lowest FDR are shown. Bar length represents -log10(FDR); color indicates fold enrichment. **(E)** ZFIN annotation enrichment analysis of flow-upregulated DEGs. The 10 terms with the lowest FDR are shown. Term labels reflect published ZFIN annotations and do not describe changes in this dataset. Terms beginning with “expressed in” refer to WT expression, terms beginning with “mutant phenotype” refer to phenotypes reported when the gene is disrupted, and terms ending with “in mutants” refer to expression changes reported in mutant, morphant or treated zebrafish. Bar length represents -log10(FDR); color indicates fold enrichment. **(F)** Heatmap of 35 flow-upregulated DEGs annotated in ZFIN as expressed in the DA, PCV or AA. Dots on the right indicate annotation to each structure. **(G)** Heatmap of 21 flow-downregulated DEGs annotated to the GOBP term amino acid metabolic process. In F and G, values are variance-stabilized expression centered to the mean of each gene (log2), and columns represent biological replicates. DA, dorsal aorta; PCV, posterior cardinal vein; AA, aortic arch.

We next examined the functional and anatomical annotations of these DEGs. Gene Ontology Biological Process (GOBP) enrichment analysis identified translation as the most significant term among flow-upregulated DEGs (FDR=6.5×10^-13^; **Figure 2D**, left; **Supplementary Table 1A**). As a complementary approach, we used DEG annotations from the Zebrafish Information Network (ZFIN), which is curated from published studies and reports gene expression patterns linked to phenotypes in zebrafish based on gene disruption studies. Flow-upregulated DEGs were enriched for genes with reported expression in the posterior cardinal vein (FDR=2.3×10^-7^), dorsal aorta (FDR=8.3×10^-6^), and aortic arch (FDR=8.3×10^-6^; **Figure 2E & Supplementary Table 1B**). The 35 flow-upregulated genes annotated to these vascular structures included endothelial-associated genes, such as *kdrl, cdh5, tek*, and *tie1*^69–71^; BMP signaling-related genes, including *acvrl1, bmp4*, and *bmpr2a*^72–74^; and genes associated with venous or lymphatic endothelial identity, including *flt4, nr2f2, lyve1b*, and *stab2*^75–78^ (**Figure 2F**). As a first pass functional validation of these results, we examined *kdrl* (human *KDR*, VEGFR2) expression in embryos continuously exposed to 20 mM BDM, as a known endothelial-specific transcript and a known endothelial cell-specific flow-regulated gene^32,79^. Hybridization chain reaction RNA fluorescence *in situ* hybridization (HCR RNA-FISH) demonstrated decreased *kdrl* mRNA transcripts in cranial vessels, the DLAV (dorsal longitudinal anastomotic vessel), and ISVs (intersegmental vessels) relative to standard flow conditions (**Figure S2B-E**).

The other enriched ZFIN terms were mainly mutant phenotypes in non-vascular tissues, such as the peripheral nervous system and fin. These terms were driven by 16 ribosomal protein genes (*rpl* and *rps*), 15 of which were also included in the GOBP translation-related term, indicating that they reflect a ribosomal gene signature rather than changes specific to these tissues (**Figure 2E, Supplementary Table 1B**). Enrichment analysis using Gene Reference into Function (GeneRIF) annotations, which link genes to functional statements curated from published studies in NCBI Gene, additionally identified terms related to blood vessel remodeling, endothelial cell migration, and sprouting angiogenesis (FDR=0.009-0.021; **Figure S2F & Supplementary Table 1C**).

Conversely, flow-downregulated DEGs were enriched for amino acid metabolic process (FDR=1.6×10^-8^), tRNA aminoacylation, and sulfur compound metabolic process (**Figure 2D**, right). The 21 downregulated genes annotated to amino acid metabolic process included aminoacyl-tRNA synthetases (*mars1, yars1, eprs1, dars1)*^48,80^, the serine biosynthesis genes *phgdh* and *psat1*^81^, and the transsulfuration pathway genes *cbsb* and *cth*^82,83^ (**Figure 2G**). The most significant ZFIN terms among flow-downregulated DEGs comprised genes whose expression was reported to increase in mutant, morphant, or treated zebrafish (83 genes, FDR=3.8×10^-5^; **Figure S2G**; **Supplementary Table 1B**). Together, these analyses identify flow-associated changes in ribosome-associated mRNAs, with increased expression of genes encoding ribosomal proteins and vascular-related proteins, and decreased expression of genes involved in amino acid metabolism.

To determine whether the flow-associated endothelial program is also reflected in human ECs *in vitro*, we characterized the transcriptional response of HUVECs to modeled flow forces using two independent *in vitro* platforms, a flow chamber and a bioreactor^3,23^. In the flow chamber, HUVECs were exposed to unidirectional shear stress alone, delivered as either laminar flow (continuous, 15 dyn/cm²) or pulsatile flow (cycled on and off at 1 Hz, 15 dyn/cm²; **Figure 3A**)^3^. In the bioreactor, we modeled the combined mechanical forces that the endothelium experiences during vascular development and remodeling. We utilized a recently developed bioreactor platform^23^ that has the capacity to apply shear stress and multi-axial strain to an EC monolayers, either individually or in combination (**Figure 4A**). In both models, we collected RNA at 24 hours after the assay started and analyzed it by RNA sequencing (n=3 biological replicates per condition; **Figure 3A and 4A**).

**Figure 3.**
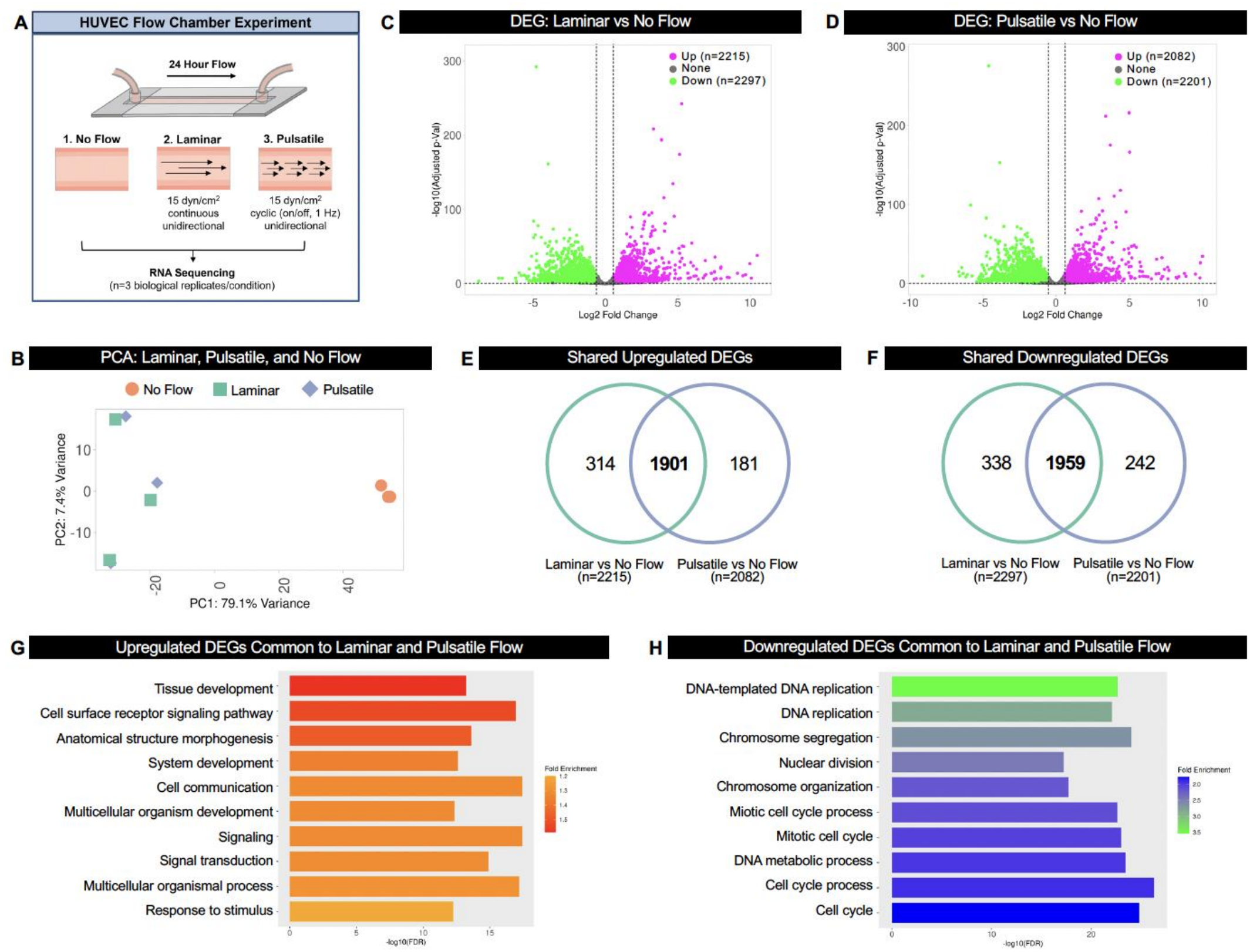
Transcriptomic responses of HUVECs to laminar and pulsatile flow. **(A)** Schematic of the HUVEC flow experiment. HUVECs were subjected to no flow, unidirectional laminar (continuous) or pulsatile (1 Hz on/off) flow at 15 dyn/cm² in a flow chamber for 24 hours, followed by RNA sequencing (n=3 per condition). **(B)** PCA of RNA-seq data. **(C-D)** Volcano plots of laminar (C) and pulsatile (D) flow vs no flow. Magenta and green indicate upregulated (C, n=2215; D, n=2082) and downregulated (C, n=2297; D, n=2201) DEGs, and gray indicates non-significant genes. Dashed lines mark the DEG cutoffs (|log2FC|≥0.585 and FDR<0.05). **(E-F)** Venn diagrams showing overlap of flow-responsive DEGs between laminar and pulsatile flow conditions. A total of 1901 upregulated (E) and 1959 downregulated (F) genes were shared between the two flow conditions. **(G-H)** GOBP enrichment analysis of shared upregulated (G) and shared downregulated (H) DEGs using iDEP, with genes detected in HUVECs (n=14047) as the background. The 10 terms with the lowest FDR are shown; up to 30 terms are listed in Supplementary Table 2. Bar length represents -log10(FDR), and color indicates fold enrichment.

**Figure 4.**
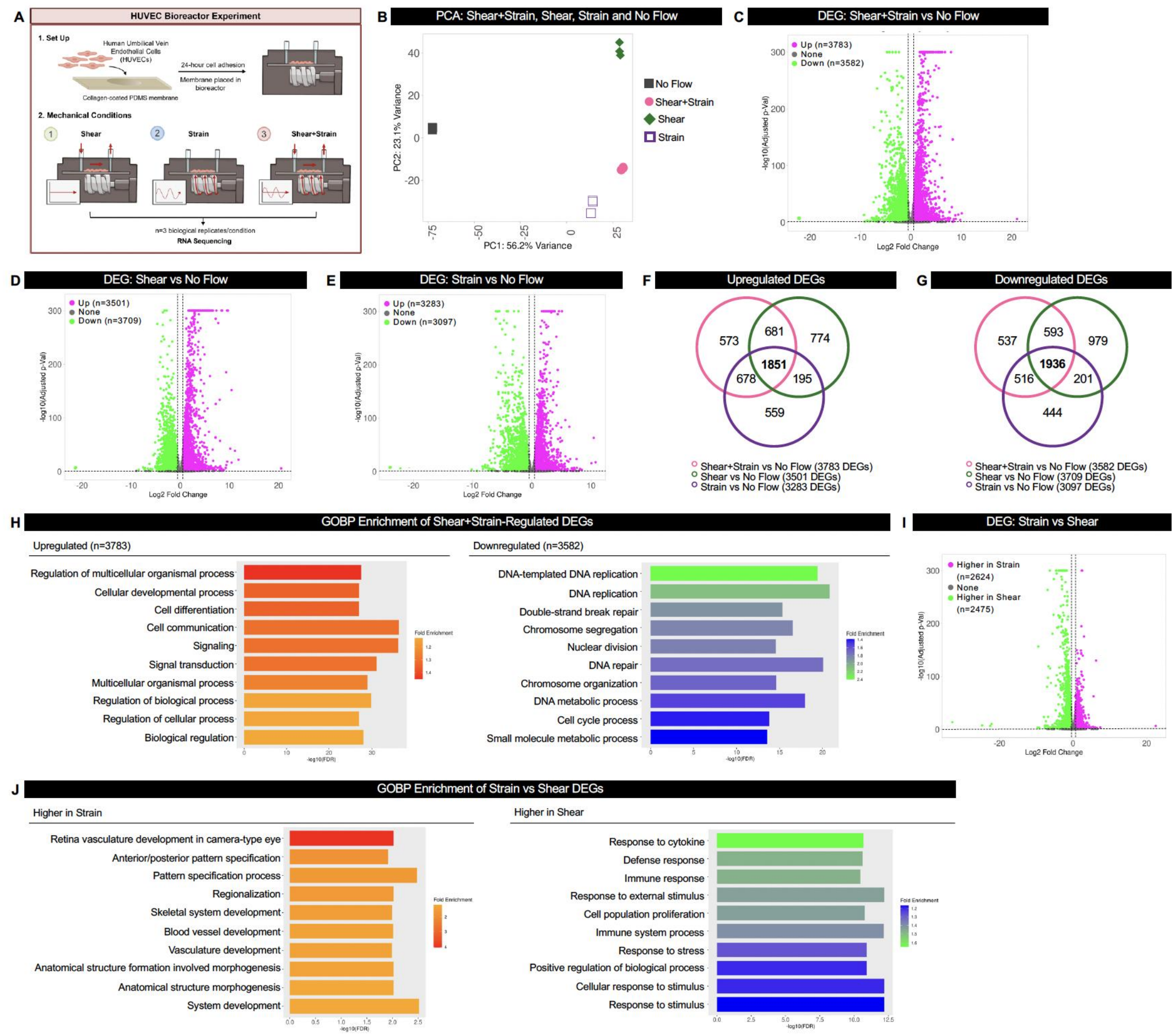
Shear, strain, and shear+strain induce shared and stimulus-specific transcriptional responses in HUVECs. **(A)** Experimental schematic. HUVECs were seeded on a collagen-coated PDMS membrane in a bioreactor and exposed to shear stress only (4 dyn/cm^2^), strain only (15% cyclic strain), or combined shear stress and strain (shear+strain) at 12 rpm for 24 hours with a no flow control, followed by RNA sequencing (n=3 per condition). **(B)** PCA of transcriptomes from all samples. PC1 (56.2% of variance) separates mechanically stimulated conditions from no flow controls, while PC2 (23.1%) separates shear stress from strain, with shear+strain positioned between them and closer to strain. **(C-E)** Volcano plots of shear+strain (C), shear (D), and strain (E) vs no flow. Magenta and green indicate upregulated (C, n=3783; D, n=3501; E, n=3283) and downregulated (C, n=3582; D, n=3709; E, n=3097) DEGs, and gray indicates non-significant genes. Dashed lines mark the DEG cutoffs (|log2FC|≥0.585 and FDR<0.05). **(F-G)** Venn diagrams showing the overlap of upregulated (F) and downregulated (G) DEGs across shear+strain, shear, and strain conditions. A total of 1851 upregulated (F) and 1936 downregulated (G) gene were shared among all three conditions. Numbers in the legends indicate the total number of DEGs identified for each condition. **(H)** GOBP enrichment analysis of shear+strain-regulated DEGs (left, upregulated; right, downregulated). **(I)** Volcano plot of strain vs shear. Magenta and green indicate genes expressed at higher levels under strain (n=2624), and shear (n=2475), respectively. **(J)** GOBP enrichment analysis of DEGs identified by direct comparison of strain and shear. Left and right panels show terms enriched among genes expressed at higher levels under strain and shear, respectively. In H and J, enrichment analysis was performed using iDEP with genes detected in the dataset as the background. Bar length represents -log10(FDR), and color indicates fold enrichment.

In the flow chamber data, PCA separated both flow-exposed groups from the no flow control along PC1, which accounted for 79.1% of the total variance (**Figure 3B**). Laminar and pulsatile samples were not separated along PC1 or PC2 (7.4%), suggesting that flow exposure, rather than flow type, was the dominant source of transcriptional variation in HUVECs in this platform. DEG analysis identified 2215 upregulated and 2297 downregulated genes under laminar flow relative to no flow, and 2082 upregulated and 2201 downregulated genes under pulsatile flow relative to no flow (|log2FC|≥0.585, FDR<0.05; **Figure 3C-D**; **Figure S3A-B**). Comparison of the two flow-responsive DEG sets revealed extensive overlap. Among upregulated genes, 1901 genes were common to both laminar and pulsatile flow, corresponding to 86% of laminar-upregulated DEGs and 91% of pulsatile-upregulated DEGs (**Figure 3E**). Similarly, 1959 downregulated genes were common to the two flow conditions, representing 85% of laminar-downregulated DEGs and 89% of pulsatile-downregulated DEGs, respectively (**Figure 3F**). Thus, laminar and pulsatile flow induced a largely shared transcriptional response in HUVECs, though this analysis discounts differences in the magnitude of response of individual genes.

GOBP enrichment analysis of the 1901 common upregulated DEGs identified broad signaling and developmental processes, including tissue development, cell surface receptor signaling pathway, and anatomical structure morphogenesis (**Figure 3G; Supplementary Table 2**). Vascular development terms were also significantly enriched, including vasculature development (FDR=2.5×10^-12^) and blood vessel development (FDR=5.4×10^-12^; **Supplementary Table 2**). Conversely, the 1959 common downregulated DEGs were enriched for cell cycle-related processes, including cell cycle, cell cycle process, mitotic cell cycle, chromosome segregation, and DNA replication (**Figure 3H; Supplementary Table 2**).

To directly assess transcriptional differences between flow conditions, we compared laminar flow directly to pulsatile flow. Baseline gene expression was nearly identical between the two conditions (Pearson *r*=0.998; **Figure S3C**), and a direct comparison identified no DEGs. However, 314 upregulated and 338 downregulated genes passed the DEG cutoff only under laminar flow, and 181 and 242 only under pulsatile flow (**Figure 3E-F**); these genes lay close to the identity line when log2FC values from the two conditions were compared (**Figure S3D**). Nearly all of them changed in the same direction in the other condition (99.7% of laminar-only and 99.5% of pulsatile-only genes), by a similar magnitude that fell just below the 1.5-fold cutoff (median absolute log2FC, 0.55). Overall, flow-induced changes were highly correlated between laminar and pulsatile flow (Pearson *r*=0.977; **Figure S3D**). Since DEG-based analysis depends on a predefined cutoff, we performed additional pre-ranked GSEA of the direct comparison using all genes. GSEA identified four broad developmental terms, including morphogenesis and neuron development, enriched in laminar relative to pulsatile flow (FDR=0.011-0.015), and no terms enriched in pulsatile flow (**Figure S3E**). Together, these results indicate that laminar and pulsatile flow conditions elicit a broadly similar transcriptional response in HUVECs, characterized by increased expression of signaling and vascular development-associated genes together with repression of cell cycle-associated genes. These findings are consistent with previous *in vitro* studies linking shear stress to endothelial differentiation-associated gene expression and cell cycle regulation^2,84^.

To identify gene regulatory programs linked to individual forces, we next compared each bioreactor condition with a no flow control. PCA showed separation of all mechanical stimulation conditions from no-flow samples along PC1 (56.2% of the total variance). PC2 (23.1%) separated shear stress from strain, with shear+strain samples positioned between them and closer to strain (**Figure 4B**). Using |log2FC|≥0.585 and FDR<0.05 cutoffs, shear+strain altered the expression of 3783 upregulated and 3582 downregulated genes, whereas shear stress alone altered 3501 upregulated and 3709 downregulated genes, and strain alone 3283 upregulated and 3097 downregulated genes relative to no flow (**Figure 4C-E; Figure S4A-C**). A large common response was observed across all three conditions, comprising 1851 upregulated and 1936 downregulated genes (**Figure 4F-G**). Each condition also showed unique DEG subsets, including 573, 774, and 559 uniquely upregulated genes and 537, 979, and 444 uniquely downregulated genes under shear+strain, shear, and strain, respectively (**Figure 4F-G**).

GOBP enrichment analysis of shear+strain-regulated DEGs showed that upregulated genes were enriched for signaling, cell communication, and cell differentiation terms, whereas downregulated genes were enriched for DNA replication, DNA repair, chromosome segregation, and cell cycle processes (**Figure 4H; Supplementary Table 3A**). Shear stress and strain alone produced a downregulated profile similar to that of shear+strain, enriched for DNA replication, DNA repair, chromosome segregation, and cell cycle terms (**Figure S4E-F; Supplementary Table 3B-C**). Upregulated genes in both conditions were enriched for signaling and cell communication terms. Beyond these shared terms, genes induced by shear stress alone were enriched for regulation of programmed cell death, response to external stimulus, and immune system process (**Figure S4E**). In contrast, the strain-induced profile centered on anatomical structure morphogenesis, cell differentiation, and cellular developmental process, more similarly resembling the shear+strain (**Figure S4F**). Thus, repression of cell cycle-associated genes was a common feature of all mechanical inputs, consistent with the laminar and pulsatile response (**Figure 3H**).

To define processes that distinguish strain from shear stress, we directly compared the two conditions. This comparison identified 2624 genes expressed at higher levels under strain and 2475 genes expressed at higher levels under shear stress (**Figure 4I**; **Figure S4D**), indicating substantial divergence between these mechanical inputs. Genes expressed at higher levels under strain were modestly enriched for development and tissue patterning terms, including retina vasculature development, pattern specification, blood vessel development, and vasculature development (FDR=3.3×10^-3^-1.0×10^-2^), whereas genes expressed at higher levels under shear stress were enriched for cytokine response, cellular defense and immune responses, cell population proliferation, and stress responses (FDR=6.8×10^-13^-3.5×10^-11^; **Figure 4J; Supplementary Table 3D**). These differences were consistent with the GO profiles of each condition relative to no flow, in which morphogenesis and differentiation terms were regulated by strain while immune and external stimulus responses were prominent under shear stress (**Figure S4E-F**). These findings indicate that strain and shear stress elicit distinct functional gene programs that work in tandem with a common transcriptional response across all conditions.

### Cross-species comparison identified a conserved flow-responsive endothelial gene program and nominated additional flow-regulated genes

To identify flow-responsive genes conserved across species and experimental systems, we mapped zebrafish DEGs to human orthologs and compared them with HUVEC DEGs from the flow chamber (laminar and pulsatile flow) and the bioreactor (shear+strain, shear, and strain). Of the 564 zebrafish flow-responsive orthologs detected in HUVECs, 227 (40.2%) and 212 (37.6%) were also differentially expressed under laminar and pulsatile flow, respectively. However, approximately half of these genes (53.3% and 52.4%) were regulated in opposite directions (**Figure S5A**). Consistent with this, zebrafish-upregulated genes were enriched among genes downregulated in both laminar and pulsatile conditions (1.6-fold, *P*=3.6×10^-5^; **Figure S5A**), indicating that a subset of flow-responsive genes are regulated differently in zebrafish and HUVECs. In contrast, 44 genes were upregulated and 51 genes were downregulated in all three conditions (zebrafish, laminar, and pulsatile flow; **Figure 5A-B)**. We refer to these 95 genes, regulated in the same direction in zebrafish and in both laminar and pulsatile flow, as zebrafish-laminar/pulsatile shared genes (**Supplementary Table 4D)**.

**Figure 5.**
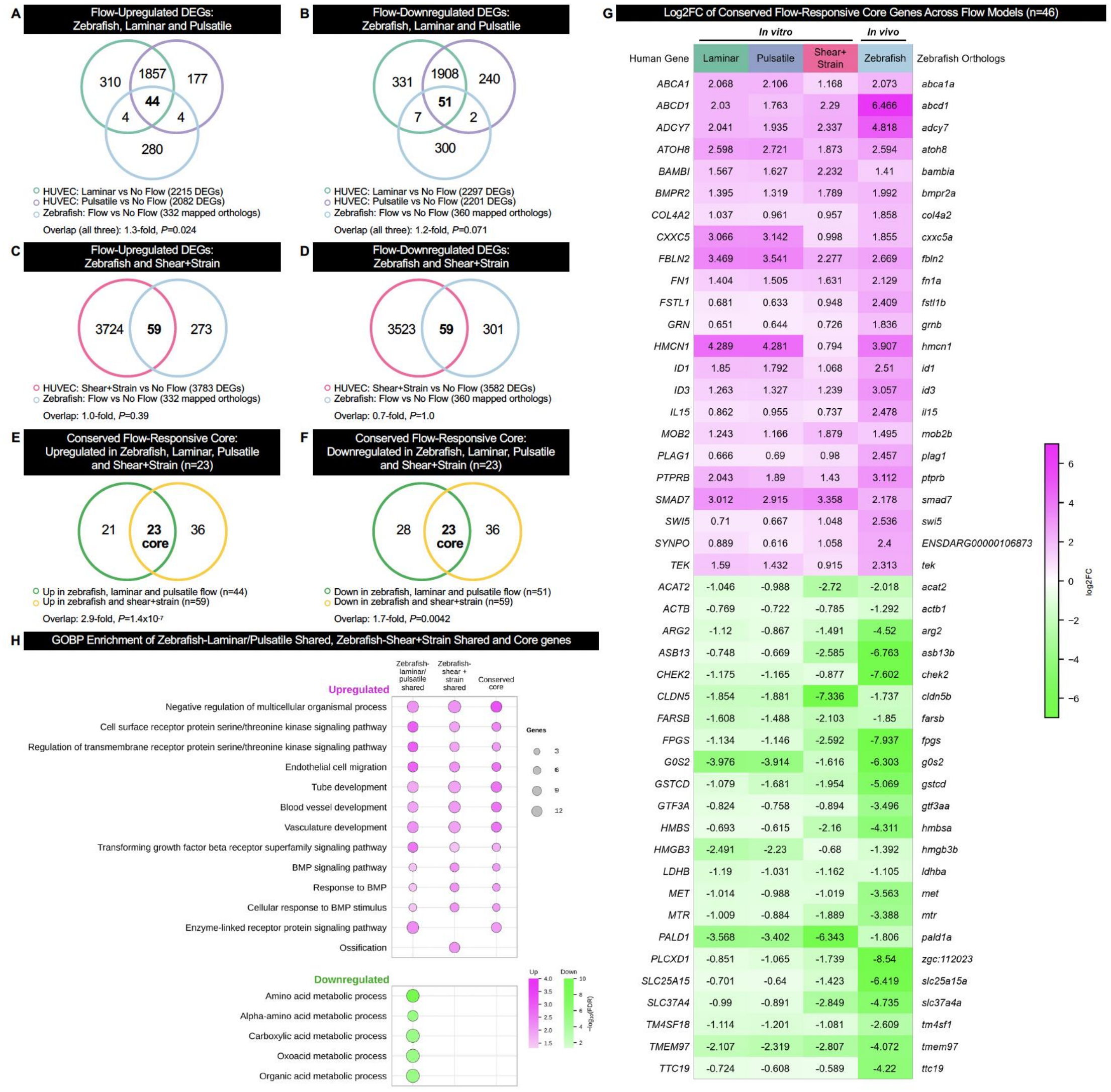
Cross-species comparison identified a conserved flow-responsive endothelial gene program. **(A-B)** Venn diagrams showing the overlap of flow-upregulated (A) and flow-downregulated (B) DEGs among zebrafish TRAP-seq (flow vs no flow) and HUVEC laminar and pulsatile flow RNA-seq (each vs no flow) datasets. **(C-D)** Venn diagrams showing the overlap of flow-upregulated (C) and flow-downregulated (D) DEGs between zebrafish TRAP-seq and HUVEC shear+strain (vs no flow) datasets. **(E-F)** Venn diagrams defining the conserved flow-responsive core. Zebrafish-laminar/pulsatile shared genes (changed in the same direction in zebrafish and in both laminar and pulsatile flow; green) were intersected with zebrafish-shear+strain shared genes (changed in the same direction in zebrafish and shear+strain; yellow). This yielded 23 upregulated (E) and 23 downregulated (F) conserved flow-responsive core genes (labeled core). In A-F, DEGs were defined as |log2FC|≥0.585 and FDR<0.05, and zebrafish DEGs were mapped to human orthologs using Ensembl BioMart (release 116; see Methods). Numbers in the legends indicate the number of DEGs in each HUVEC comparison or the number of mapped zebrafish orthologs (A-D), or the size of each shared gene set (E-F). Overlap enrichment is shown as observed/expected overlap (fold) with *P* values from a one-sided hypergeometric test among genes detected in all compared datasets (see Figure S5 for details). **(G)** Log2FC of the 46 conserved flow-regulated core genes in HUVECs under laminar, pulsatile, and shear+strain conditions (*in vitro*) and in zebrafish ECs (*in vivo*), each relative to no flow. Zebrafish orthologs are listed on the right. Values are shown in each cell. Magenta and green indicate upregulation and downregulation, respectively, and color intensity indicates the magnitude of change. (**H**) GOBP enrichment analysis of zebrafish-laminar/pulsatile shared, zebrafish-shear+strain shared, and core genes, performed with clusterProfiler using genes detected in all compared datasets as the background. Terms shown are the union of five terms with the lowest FDR from each gene set. Dots indicate terms with FDR<0.05. Dot size indicates the number of genes, and color indicates -log10(FDR). No terms reached FDR<0.05 for downregulated zebrafish-shear+strain shared or conserved flow-responsive core genes. Gene lists and full enrichment results provided in Supplementary Table 4.

We next compared zebrafish flow-responsive genes with shear+strain-regulated HUVEC genes. 47.2% (274 of 580) of zebrafish flow-responsive orthologs detected in the bioreactor dataset were also differentially expressed under shear+strain. In addition, 56.9% of these were regulated in opposite directions, and the same direction overlap (zebrafish-shear+strain shared genes; **Supplementary Table 4E**) did not exceed that expected by chance for upregulated (59 genes, 1.0-fold, *P*=0.39) or downregulated genes (59 genes, 0.7-fold, *P*=1.0; **Figure 5C-D**). Shear stress and strain alone showed similar results (**Figure S5B**). Instead, zebrafish-downregulated genes were enriched among genes upregulated in each of the three bioreactor conditions (1.3- to 1.4-fold, *P*=6.2×10^-4^ to 0.011; **Figure S5B**). Because each bioreactor condition altered more than 6000 genes, these broad responses likely reduced the specificity needed to detect a significant overlap with the zebrafish response.

Therefore, we asked whether zebrafish-laminar/pulsatile shared genes were regulated in the same direction in the bioreactor datasets, as this is an independent *in vitro* system. Of the 44 upregulated zebrafish-laminar/pulsatile shared genes, 39 were detected in the bioreactor, and 23 of these were also upregulated by shear+strain, 2.9-fold more than expected by chance (*P*=1.4×10^-7^). Similarly, of the 51 downregulated zebrafish-laminar/pulsatile shared genes, 23 were also downregulated by shear+strain (1.7-fold, *P*=0.0042; **Figure 5E-F; Figure S5C**). Shear stress and strain alone each showed the same pattern, with the strongest enrichment under strain (upregulated, 3.0-fold, *P*=4.2×10^-7^; downregulated, 2.0-fold, *P*=1.9×10^-4^; **Figure S5C**). We defined these 46 genes, which were regulated in the same direction in zebrafish, laminar, pulsatile, and shear+strain conditions, as a conserved flow-responsive core. Upregulated conserved flow-responsive core genes included endothelial receptor genes (*TEK, PTPRB*), BMP/TGF-β signaling components (*BMPR2, SMAD7, ID1, ID3, BAMBI, ATOH8*), and extracellular matrix genes (*FN1, COL4A2, FBLN2, HMCN1*), whereas downregulated genes included metabolic enzymes (*ACAT2, LDHB, MTR, FPGS, HMBS*) (**Figure 5G; Supplementary Table 4F**). When the direction of regulation was ignored, 123 genes were differentially expressed in zebrafish and under laminar, pulsatile, and shear+strain conditions, more than expected by chance (1.3-fold; *P*=5.8×10^-4^; **Supplementary Table 4G**). Of these 123 genes, 46 are the conserved flow-responsive core genes that changed in the same direction in all four conditions. An additional 55 genes changed in the same direction under laminar, pulsatile, and shear+strain conditions but in the opposite direction in zebrafish. The remaining 22 genes, including *PHGDH*, *PSAT1*, and *TRIB3*, changed in the same direction under laminar and pulsatile flow but in the opposite direction under shear+strain.

GOBP enrichment analysis showed that endothelial cell migration, receptor serine/threonine kinase (BMP/TGF-β) signaling, and vascular development terms were enriched among the conserved upregulated genes in all three gene sets (zebrafish—laminar/pulsatile shared, zebrafish—shear+strain shared, and conserved flow-responsive core genes; **Figure 5H; Supplementary Table 4A-C**). In the conserved flow-responsive core, blood vessel development and endothelial cell migration were among the most significant terms (FDR=2.7×10^-3^), and response to laminar fluid shear stress was also enriched (*ABCA1, SMAD7, ADCY7*; FDR=0.010; **Supplementary Table 4C**). Downregulated genes showed a different pattern. Amino acid metabolism was enriched only among downregulated zebrafish—laminar/pulsatile shared genes (FDR=7.1×10^-10^; **Supplementary Table 4A**), and no terms were identified as enriched among downregulated genes in the zebrafish— shear+strain shared or conserved flow-responsive core genes (**Figure 5H**). This suppression of amino acid metabolism, including serine biosynthesis genes, was not seen in the bioreactor, where *PHGDH* and *PSAT1* were instead upregulated by shear+strain (**Supplementary Table 4D**).

To test whether the core genes share upstream transcriptional regulators, we examined their overlap with transcription factor targets (TRRUST) and MSigDB Hallmark gene sets (**Supplementary Table 4H**). The upregulated core genes were enriched for the Hallmark TGF-β signaling set (*BMPR2, ID1, ID3*, *SMAD7*; FDR=8.5×10^-6^) and for annotated targets of *SMAD1, SMAD3, SMAD4*, and *SMAD5* (*BAMBI, COL4A2, FN1, ID3*, *SMAD7*; FDR=0.0076-0.031). The downregulated core genes did not point to a common regulator. Transcription factor terms enriched among them were each supported by one or two genes, most often MET, and enriched Hallmark sets, mTORC1 signaling and cholesterol homeostasis, each included two or three genes. Together, these analyses identify a conserved endothelial program of migration, BMP/TGF-β signaling, and vascular development that is reproduced across species and flow models and is enriched for SMAD target genes.

To confirm that flow was truly altered across these platforms, based on previously validated functional results in the literature, we confirmed the regulation of *KLF2/klf2a* as a known canonical flow-responsive transcription factor^85,86^. *KLF2* mRNA expression was upregulated in HUVECs exposed to laminar or pulsatile flow (**Figure 6A**) and was also higher under shear+strain in bioreactor platform (**Figure 6B**). Similarly, *klf2a* mRNA expression was increased in zebrafish ECs under flow conditions compared with BDM-treated, no-flow controls (**Figure 6C**).

**Figure 6.**
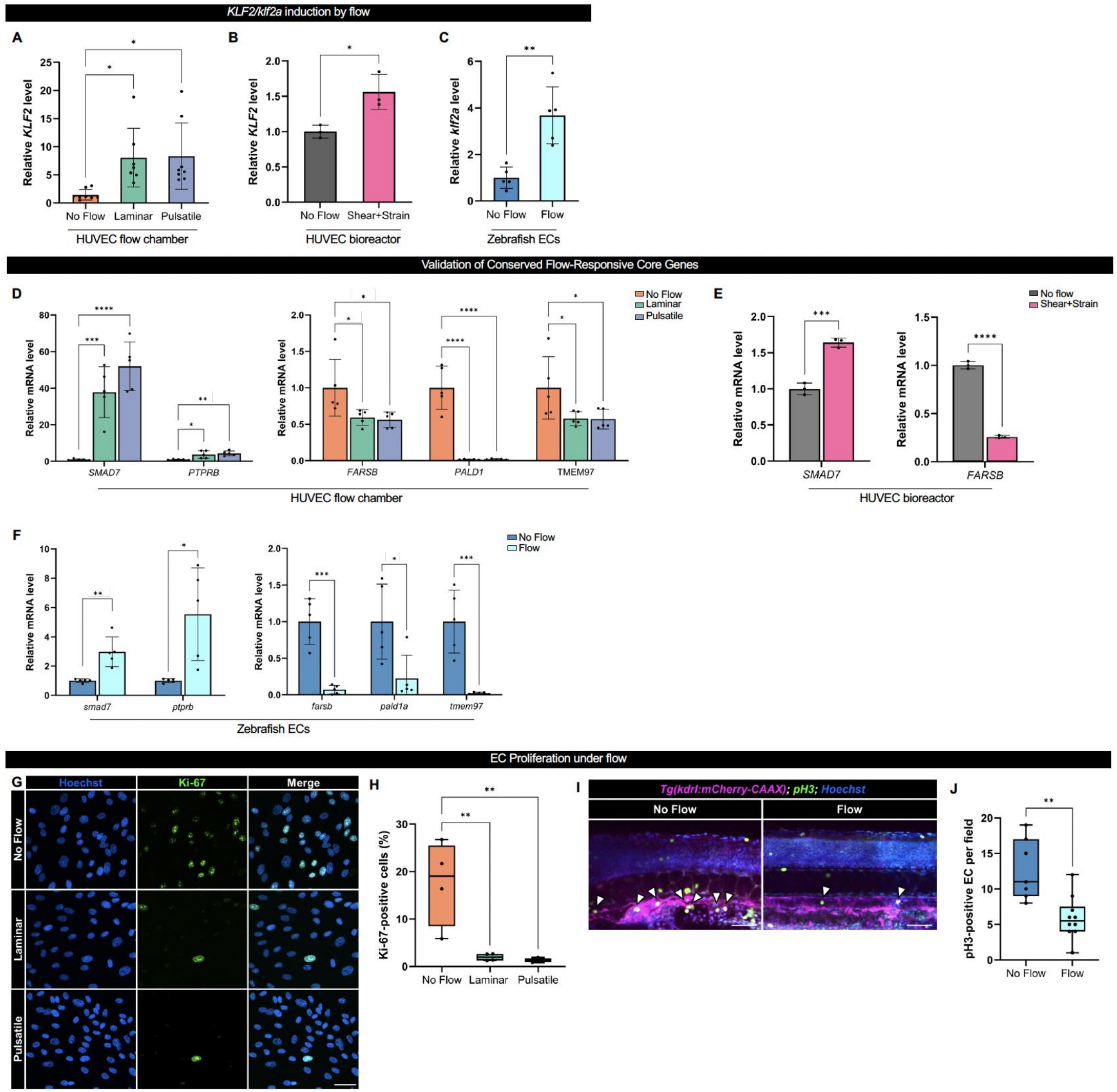
Flow induces *KLF2/klf2a* and conserved core genes and reduces EC proliferation across models. **(A-C)** qRT-PCR of *KLF2/klf2a.* **(A)** *KLF2* mRNA expression in HUVECs exposed to no flow (n=8), laminar (n=7), or pulsatile (n=8) flow for 24 hours in a flow chamber. **(B)** *KLF2* mRNA expression in HUVECs exposed to no flow or shear+strain for 24 hours in the bioreactor. Data is from one experiment (n=1); dots indicate technical replicates. **(C)** *klf2a* mRNA expression in zebrafish ECs isolated by TRAP from flow (n=5) and BDM-treated no flow (n=5) embryos at 48 hpf. **(D-F)** Relative mRNA transcript expression levels of selected conserved flow-responsive core genes measured by qRT-PCR. **(D)** Upregulated (left; *SMAD7*, *PTPRB*) and downregulated (right; *FARSB, PALD1, TMEM97*) genes in HUVECs exposed to no flow, laminar or pulsatile flow in the flow chamber (n=5 independent experiments per condition) **(E)** Upregulated (left; *SMAD7*) and downregulated (right; *FARSB*) genes in HUVECs exposed to no flow or shear+strain in the bioreactor. Data is from one experiment (n=1); dots indicate technical replicates. **(F)** Upregulated genes (left; *smad7*, *ptprb*) and downregulated (right; *farsb, pald1, tmem97*) in zebrafish ECs isolated by TRAP from flow (n=5) and BDM-treated no flow (n=5) embryos at 48 hpf. In A-F, mRNA levels were normalized to *GAPDH* (HUVECs) or *rpl19* (zebrafish). **(G)** Representative immunofluorescence images of Ki-67-positive (green) HUVECs after exposure to no flow, laminar, or pulsatile flow for 24 hours. Cells were co-stained with Hoechst for nuclear identification (blue). Scale bar=50 µm. **(H)** Quantification of Ki-67-positive HUVECs (n=4 independent experiments per condition). The percentages of Ki-67-positive cells were 17.65% (no flow), 1.98% under laminar flow, and 1.30% under pulsatile flow. In each experiment, at least 25 non-overlapping fields (approximately 300 cells per field; >5000 cells in total) were counted per condition. Each dot represents an independent experiment. **(I)** Representative of whole-mount immunofluorescent images of phospho-histone H3 (pH3)-positive endothelial cells in trunk vessels of *Tg(kdrl:mCherry-CAAX*)*^y171^* embryos under flow and no flow conditions at 48 hpf. ECs are shown in magenta, pH3 in green, and nuclei in blue. Arrowheads indicate pH3-positive ECs. Scale bar=50 µm. **(J)** Quantification of pH3-positive ECs per field under no flow (n=7) and flow (n=10) conditions. Each dot represents an individual zebrafish. For panels A-F, data are presented as mean±SD. For panels H and J, data are presented as box plots showing the median and interquartile range, with whiskers indicating the minimum and maximum. Statistical analyses were performed using one-way ANOVA with Dunnett multiple comparisons test (A, D, and H), and unpaired Student’s t-test (C, F, and J). *\*P*<0.05*, \*\**P<0.01*, ***P*<0.001, *\*\*\*\*P*<0.0001.

To test whether the core genes respond when flow is abolished independently of BDM (which inhibits cardiac contraction and could also act directly on ECs), we reanalyzed a published scRNA-seq dataset of 2 dpf WT zebrafish embryos in which blood flow was abolished by *tnnt2a* morpholino knockdown, with control morpholino-injected embryos used as the flow-positive controls (GSE275308)^62^. ECs were identified by marker gene expression, and pseudobulk EC expression was compared between flow and static conditions. In WT embryos, *klf2a* and *klf2b* were both higher under flow than under static conditions, confirming loss of the flow response in *tnnt2a* morphants (**Figure S6A**). Among the 30 core genes expressed in ECs (mean CPM≥10), 23 changed in the same direction as in our TRAP-seq data (*P*=0.003), including *smad7*, *ptprb*, *farsb,* and *pald1a* (**Figure S6B**). The difference in mean log2FC between upregulated and downregulated core genes was also larger than that of expression-matched random gene sets (*P*<0.001; **Supplementary Table 5B**). As a negative control, genes that were unchanged in our TRAP-seq data (n=1831) remained near zero in this dataset (median log2FC, 0.04), whereas core upregulated and downregulated genes shifted in the expected directions (**Figure S6C**; **Supplementary Table 5C**). *ldlr^-/-^* embryos showed the same pattern (25 of 30 genes; *P*=1.6×10^-4^; **Supplementary Table 5B**).

To validate representative genes from the cross-species conserved flow-responsive core identified in **Figure 5G**, we performed qRT-PCR on newly collected RNA samples from all experimental platforms. In HUVECs, the upregulated core genes *SMAD7* and *PTPRB* were increased, and the downregulated core genes *FARSB*, *PALD1,* and *TMEM97* were decreased, under both laminar and pulsatile flow compared with no flow (**Figure 6D**). Under shear+strain, *SMAD7* was increased, and *FARSB* was decreased (**Figure 6E**). The zebrafish orthologs of these genes showed the same pattern in EC transcripts collected via TRAP protocols, with increased *smad7* and *ptprb* and decreased *farsb*, *pald1a,* and *tmem97* under flow (**Figure 6F**). We also validated zebrafish—laminar/pulsatile shared genes that fell out of the core response genes when shear+strain was included as a variable, suggesting these are likely more shear stress-linked transcriptional responses. *CH25H*, *SLCO2A1,* and *CXCL12* were all significantly increased under both laminar and pulsatile flow, whereas *TRIB3*, *PHGDH,* and *PSAT1* were reduced under the same conditions (**Figure S7A**). The corresponding zebrafish orthologs showed concordant regulation in ECs, with increased expression of *ch25h, slco2a1,* and *cxcl12b* and reduced expression of *trib3, phgdh,* and *psat1* under flow relative to BDM-treated no flow conditions (**Figure S7B**). Because flow repressed cell cycle genes in HUVECs (**Figure 3H & 4H**), we asked whether this was accompanied by reduced EC proliferative activity. In HUVECs, the percentage of Ki-67-positive cells was markedly reduced under both laminar (1.98%) and pulsatile flow (1.30%) compared with the no flow condition (17.65%) (**Figure 6G-H**), consistent with previous studies^87^. In zebrafish, phospho-histone H3-positive ECs were more numerous in BDM-treated no-flow embryos than in embryos with flow at 48 hpf, following 26 hours of flow inhibition (**Figure 6I-J**).

Taken together, these cross-species analyses identified 46 core genes that respond to flow in the same direction in zebrafish and in HUVEC (laminar, pulsatile, and shear+strain), a response confirmed by qRT-PCR and largely reproduced in *tnnt2a* morphants lacking flow. Many additional genes responded to flow in both species, but their direction frequently differed between zebrafish and HUVECs. Among the *in vitro* conditions, those that included strain best matched the responses shared by zebrafish and the flow chamber.

## Discussion

Hemodynamic forces shape how vascular networks form, remodel, and stabilize in zebrafish and other vertebrates across development and in disease^25,29,31,32,88^. Studying the endothelial gene expression that underlies these processes involves a trade-off between physiological context and experimental control. In animal models, ECs remain within their native vessels, but flow is typically manipulated as a whole, and its effects are difficult to separate from systemic and tissue-level changes. *In vitro* systems allow individual forces to be controlled precisely, but by necessity have to simplify the cellular composition and microenvironmental cues contributing to living vessels. Here, we used the endothelial response to flow loss in zebrafish as an *in vivo* reference to benchmark two *in vitro* platforms, one varying the flow waveform and the other the type of mechanical force. A set of 46 genes responded concordantly in zebrafish ECs and in HUVECs exposed to either our flow chamber regimens or to combined shear and strain. These genes were enriched for EC migration and BMP/TGF-β signaling, included known SMAD target genes, and largely kept their direction when flow was eliminated by *tnnt2a* knockdown rather than by BDM^62^. A larger group of genes changed with flow in zebrafish and in all three HUVEC conditions, but often in opposite directions, so flow sensitivity was shared more widely than the direction of the change. In the bioreactor, conditions that included strain recapitulated genes shared by zebrafish and the flow chamber better than shear alone, indicating that forces applied *in vitro* influence how closely HUVECs resemble zebrafish ECs. These findings identify endothelial genes whose regulation by flow is conserved across species and platforms and that can serve as a reasonable standard for judging *in vitro* models.

At the genome-wide level, zebrafish flow-responsive genes that also responded in HUVECs did so in both directions. Of the 488 genes upregulated by flow in zebrafish ECs, 268 had detected human orthologs, and 44 were upregulated under both laminar and pulsatile flow, whereas 62 were downregulated. Both numbers exceeded those expected by chance. Genes downregulated in zebrafish showed no enrichment under laminar and pulsatile flow (**Figure S5A**). Under shear+strain, same-direction changes occurred at chance level, whereas zebrafish-downregulated genes were upregulated more often than expected (**Figure S5B**). Regardless of direction, 123 genes changed in zebrafish and in HUVECs under laminar, pulsatile, and shear+strain conditions, more than the 94 expected by chance (1.3-fold, *P*=5.8×10^-4^; **Supplementary Table 4G**). By direction of change, these genes formed three groups: 46 genes changed concordantly in all four datasets and constitute the core, 55 changed oppositely in zebrafish relative to all three HUVEC conditions, and 22 deviated only under shear+strain. The two discordant groups likely arise from different sources. First, the zebrafish-specific group included ribosomal protein genes (e.g., *RPL29, RPS8*) and DNA replication genes (e.g., *GINS1, PCLAF*) that increased in zebrafish ECs but decreased in HUVECs. This may reflect differences in the TRAP ribosome-associated versus total mRNA collection methods used when collecting zebrafish ECs versus cultured ECs. TRAP was chosen and prioritized in the zebrafish to enable collection of EC-specific mRNA from cells that remained in their native environment, bypassing the need to dissociate the embryos for FACS sorting or other manipulations. However, differences in temporal regulation and composition of mRNAs being transcribed (total mRNA) versus translated (TRAP) likely underlie some of the discordance noted. Second, the shear+strain-specific group included the serine biosynthesis genes *PHGDH* and *PSAT1*, which, together with *TRIB3, STC2*, and *ATF4*, were repressed in zebrafish ECs and under laminar and pulsatile flow but induced under shear+strain (**Supplementary Table 4D**). Because these genes are known *ATF4* targets^89–93^, this pattern suggests activation of the ATF4-dependent integrated stress response under shear+strain^93^, although its upstream trigger, such as amino acid limitation or endoplasmic reticulum stress, was not identified. Cell cycle genes nonetheless remained repressed under shear+strain (**Figure 4H**), suggesting that the two programs can be uncoupled. Restricting the core to genes regulated in the same direction in all four conditions therefore yields a defined set of flow-responsive genes, while the discordant genes may mark context-dependent responses.

In zebrafish, BDM was used to suppress cardiac contraction during a defined treatment window, allowing comparison of EC ribosome-associated transcripts between flow and no-flow states^94^. Flow-upregulated DEGs were enriched for genes expressed in the dorsal aorta, posterior cardinal vein, and aortic arch (**Figure 2E; Supplementary Table 1B**) and for GeneRIF terms related to blood vessel remodeling, EC migration, and sprouting angiogenesis (**Figure S2F**; **Supplementary Table 1C**), including *kdrl*, *cdh5*, *tek*, *ptprb*, *flt4*, *acvrl1*, *stab2*, *foxc1b*, and *cxcl12b* (**Figure 2F**). These data support a flow-associated vascular development program in ECs *in vivo*. Because BDM inhibits myosin ATPase^67^ and can alter cardiac electrophysiology^94^, we asked whether the core genes also respond when flow is abolished genetically. In a published scRNA-seq dataset using *tnnt2a* knockdown^62^, 23 of 30 expressed core genes changed in the same direction as in our TRAP-seq data, including *smad7, ptprb, farsb,* and *pald1a*, which were validated by qRT-PCR (**Figure 6F**). Core genes also shifted more than genes that were unchanged in our TRAP-seq data (**Figure S6C**). Two features of the TRAP-seq design suggest follow-up directions. First, ECs were pooled from whole embryos at a single stage (48 hpf), combining vascular beds with different sensitivities to flow loss (**Figure 1; Figure S1**); stage- and bed-specific profiling of cranial versus trunk vessels could identify the most flow-dependent endothelial populations and gene signatures. Second, ribosome-associated abundance reflects both transcript level and ribosome association, which may contribute to the enrichment of ribosomal protein transcripts among flow-upregulated genes. In the future, EC-specific translational profiling in genetic no flow models, paired with total RNA from the same cells, would separate changes in translation from changes in transcript abundance.

The conserved core provides a set of cross-species candidate flow-responsive genes. Upregulated core genes included endothelial signaling regulators (*TEK*, *PTPRB*), BMP/TGF-β signaling components (*BMPR2*, *SMAD7*, *ID1*, *ID3*, *BAMBI*, *ATOH8*), extracellular matrix genes (*FN1*, *COL4A2*, *FBLN2*, *HMCN1*), and lipid transporters (*ABCA1*, *ABCD1*), whereas downregulated core genes included metabolic genes linked to one-carbon metabolism (*MTR*, *FPGS*), the aminoacyl-tRNA synthetase subunit *FARSB*, and other metabolic pathways (*ACAT2*, *LDHB*, *HMBS*, *SLC25A15*, *SLC37A4*) (**Figure 5G; Supplementary Table 4F**). Among the upregulated genes, *ABCA1*, *SMAD7*, and *ADCY7* are annotated to respond to laminar fluid shear stress (**Supplementary Table 4C**), and laminar shear stress has been shown to induce *SMAD7*^95^ and LXR-dependent *ABCA1*^96^ expression in ECs. The upregulated core was also enriched for SMAD-regulated genes, including *ID3, SMAD7, BAMBI, FN1*, and *COL4A2* (**Supplementary Table 4H**). Because shear stress potentiates BMP9–ALK1 signaling through SMAD1/5, which suppresses EC proliferation and promotes vessel stabilization^97^, this enrichment raises the possibility that BMP/TGF-β–SMAD signaling contributes to the conserved upregulated program. In contrast, downregulated core genes were not linked to a common transcriptional regulator, and the Hallmark terms enriched among them, mTORC1 signaling and cholesterol homeostasis, each included only two or three genes (**Supplementary Table 4H**), consistent with their distribution across separate metabolic pathways.

In our platform, laminar and pulsatile flow elicited nearly identical responses in HUVECs, with no DEGs in a direct comparison and highly correlated log2FC values (r=0.977; **Figure S3D**), and both induced *KLF2* (**Figure 6A**). This agrees with the observation that *KLF2* remains induced when pulsatile flow retains a net forward direction while being suppressed under oscillatory flow^98^. Because our pulsatile regime was unidirectional, testing reversing flow in the same platform could reveal which core genes are lost under atheroprone conditions and extend the core toward disease-relevant settings.

Whereas changing the flow waveform altered few, if any, genes, changing the type of force altered thousands (2624 and 2475 genes higher under strain and shear, respectively; **Figure 4I**). Strain preferentially engaged developmental programs, including morphogenesis and vascular development, whereas shear alone favored cytokine, immune, and stress responses (**Figure 4J; Figure S4E-F**). The shear+strain profile resembled strain more closely than shear. Core genes shared with zebrafish and laminar/pulsatile flow were most strongly retained under strain (**Figure S5C**). Shear+strain lay closer to strain than to shear by PCA (**Figure 4B**) but was not simply a sum of the two forces, as 573 genes were upregulated and 537 downregulated uniquely by the combined stimulus (**Figure 4F-G**).

Genes shared between zebrafish and the flow chamber were reproduced under all three bioreactor conditions, most strongly under strain and least under shear alone (**Figure S5C**). Because developing vessels experience both forces, these data imply that strain may contribute disproportionately to the developmental gene program seen in zebrafish ECs, while shear may drive stress and immune-related responses that matter more in inflammatory or low-shear settings. However, shear stress in the bioreactor (4 dyn/cm²) was lower than in the flow chamber (15 dyn/cm²), so the stronger concordance under strain and the stress- and immune-related profile under shear alone may partly reflect differences in shear magnitude rather than an intrinsic difference between the two forces. Varying strain amplitude, strain frequency, and shear magnitude independently, and comparing the resulting programs with those of specific vascular beds and remodeling stages *in vivo*, would distinguish these explanations and help identify which *in vitro* configuration best reflects a given endothelial context.

Repression of cell cycle genes in every HUVEC condition, together with reduced Ki-67 in HUVECs and fewer pH3-positive ECs in flow-exposed zebrafish embryos (**Figure 6G-J**), is consistent with previously reported flow-induced growth arrest. Arterial-level shear activates Notch signaling in ECs, which upregulates GJA4 (Cx37) and CDKN1B (p27) to arrest the cell cycle^84^. Disrupting this pathway in the developing mouse retina causes EC hyperproliferation and loss of arterial specification^84^. Conversely, disturbed flow increases EC proliferation in the partially ligated mouse carotid^99^. Examining *CDKN1B*, *CDKN1A*, and *GJA4* levels across our HUVEC and zebrafish datasets, and testing whether Notch inhibition relieves cell cycle repression and alters core gene expression, would link growth arrest to the BMP/TGF-β and vascular development programs represented in the core.

Among the upregulated core genes, *PTPRB* increased in all four RNA-seq comparisons together with *TEK*, which encodes Tie2 (**Figure 5G**). The increase in *PTPRB* was also reproduced in the independent *tnnt2a* dataset (**Figure S6B**) and confirmed by qRT-PCR in HUVECs under laminar and pulsatile flow and in zebrafish ECs (**Figure 6D, F**). VE-PTP, a receptor-type tyrosine phosphatase encoded by PTPRB, restrains Tie2 activity during vascular development^100^. Laminar shear stress has been reported to activate Tie2 at endothelial junctions by displacing VE-PTP, and this activation is absent where flow is disturbed^101,102^. Our data add that flow raises PTPRB and TEK expression in both species, suggesting that the conserved core captures components of flow-dependent junctional stabilization. Co-induction of ECM genes (**Figure 5G**) is likewise compatible with vascular maturation^103^. Comparing VE-PTP and Tie2 abundance, localization, and phosphorylation, together with barrier function, in the flow chamber and bioreactor, and testing *ptprb* or *tek* perturbation in zebrafish, would determine whether these genes mediate flow-induced junctional stabilization.

In summary, zebrafish and human ECs share a set of flow-responsive genes whose direction of change is conserved across flow platforms. These genes remained largely concordant in *tnnt2a*-knockdown embryos without circulation and include components of BMP/TGF-β–SMAD and Tie2 signaling, linking our findings to previously established endothelial responses to flow. Outside this set, a broader set of genes changed in discordant directions that appeared to depend on species, measurement approach, or mechanical setting. These genes likely still represent real flow-responsive genes; however, their regulation is likely more complex and context specific. The conserved core genes, together with the broader zebrafish and HUVEC datasets generated here, serve as a starting point for identifying flow-regulated genes that shape endothelial function in development and disease. More broadly, by connecting endothelial gene expression *in vivo* with that under defined forces *in vitro*, this work provides a framework for dissecting how individual mechanical inputs shape vascular growth, remodeling, and flow-related pathology. Distinguishing conserved from context-dependent endothelial flow responses will help translate findings from cultured cells to intact vascular beds.

## Funding

This work was supported by grants from the National Institutes of Health/NIGMS R35GM161656 (ANS); NICHD R00HD098273 (MVG); CPRIT RP260761 and CPRIT RP230204 (SAR); NHLBI K99HL171944 (SC); AHA 26PRE1564377 (EL); NHLBI T32HL007081 (AF); and NIGMS T32GM141848 (MH).

## Conflict of interest

The authors declare that they have no conflicts of interest with the contents of this article.

## Data availability

All data reported in this article are available from the corresponding author upon request. All sequencing data are deposited in GEO (GSE358846).

## Author contributions

JL, JA, PB, JDB, MVG, AF, SAR, and ANS conceptualization; JL, MVG, AF, SAR, and ANS methodology; JL, AL, JA, EL, MH, PC, SC, YY, AGH, AS, AF data collection, analysis, and visualization; JL, SAR, and ANS writing–original draft; JL, AL, JA, EL, MH, PC, SC, YY, AGH, AS, PB, JDB, MVG, AF, SAR, and ANS writing–review & editing; SAR and ANS project supervision.

---

**Figure S1.**
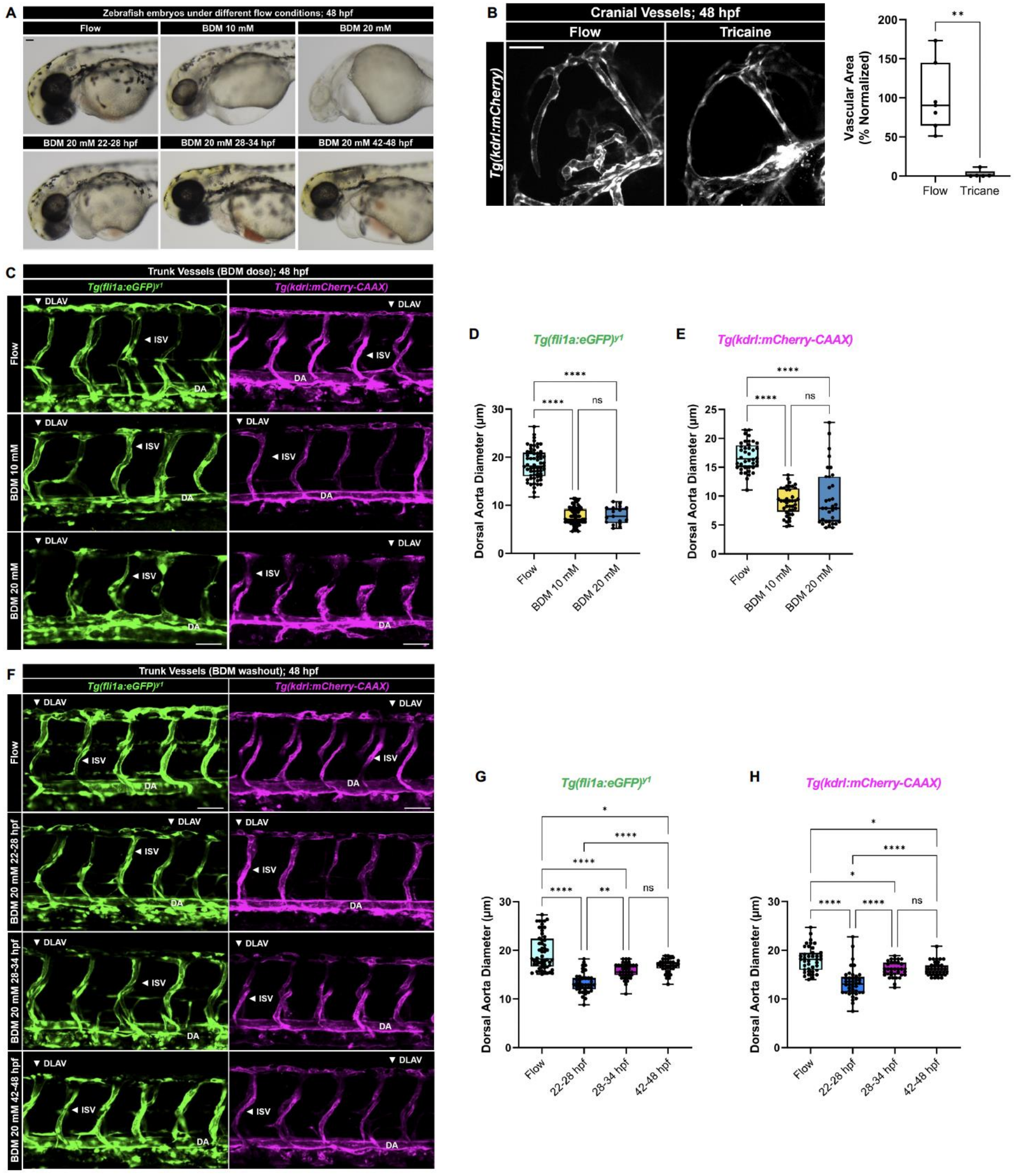
Effects of BDM and tricaine on zebrafish vascular morphology. (**A**) Bright-field images of zebrafish embryos at 48 hpf under the following conditions: untreated embryos with normal blood flow (flow); continuous treatment with 10 mM BDM from 22 to 48 hpf; continuous treatment with 20 mM BDM from 22 to 48 hpf; or treatment with 20 mM BDM during the indicated 6-hour intervals (22-28, 28-34, or 42-48 hpf) followed by washout where applicable. Scale bar=500 µm. **(B)** Representative confocal images of cranial vasculature 48 hpf in flow embryos and embryos treated with tricaine (0.025%) from 22 to 48 hpf in *Tg(kdrl:mCherry)* embryos, and quantification of cranial vascular area (flow, n=7; tricaine, n=5), expressed as a percentage of the mean value of the flow group. Scale bar=50 µm. **(C)** Representative confocal images of trunk vasculature at 48 hpf in flow embryos versus embryos treated continuously with 10 mM or 20 mM BDM on the *Tg(fli1a:eGFP)^y1^* (green) and *Tg(kdrl:mCherry-CAAX*)*^y171^* (magenta) transgenic lines. Scale bar=50 µm. **(D-E)** Quantification of DA diameter under flow, BDM 10 mM, and BDM 20 mM conditions in *Tg(fli1a:eGFP)^y1^* (D; flow, n=61; BDM 10 mM, n=61; BDM 20 mM, n=17) and *Tg(kdrl:mCherry-CAAX*)*^y171^* (E; flow, n=40; BDM 10 mM, n=40; BDM 20 mM, n=33) lines. **(F)** Representative confocal images of trunk vessels at 48 hpf following the indicated BDM treatment and washout intervals. Scale bar=50 µm. **(G-H)** Quantification of DA diameter in *Tg(fli1a:eGFP)^y1^* embryos (G; flow, n=55; 22-28 hpf, n=41; 28-34 hpf, n=35; 42-48 hpf, n=35) and *Tg(kdrl:mCherry-CAAX*)*^y171^* embryos (H; flow, n=40; 22-28 hpf, n=40; 28-34 hpf, n=34; 42-48 hpf, n=35). In each panel, the flow group consisted of untreated sibling embryos from the same clutches as the treated embryos. In B, D, E, G, and H, each dot represents an individual zebrafish. Data are presented as box plots showing the median and interquartile range, with whiskers indicating the minimum and maximum. Statistical analyses were performed using the Mann-Whitney U test (B), Brown-Forsythe and Welch ANOVA with Dunnett’s T3 multiple comparisons test (D) and the Kruskal-Wallis test with Dunn’s multiple comparisons test (E, G, and H). *\*P*<0.05*, \*\**P<0.01*, ****P*<0.0001; ns, *P*>0.05. DA, dorsal aorta; DLAV, dorsal longitudinal anastomotic vessel; ISV, intersegmental vessel

**Figure S2.**
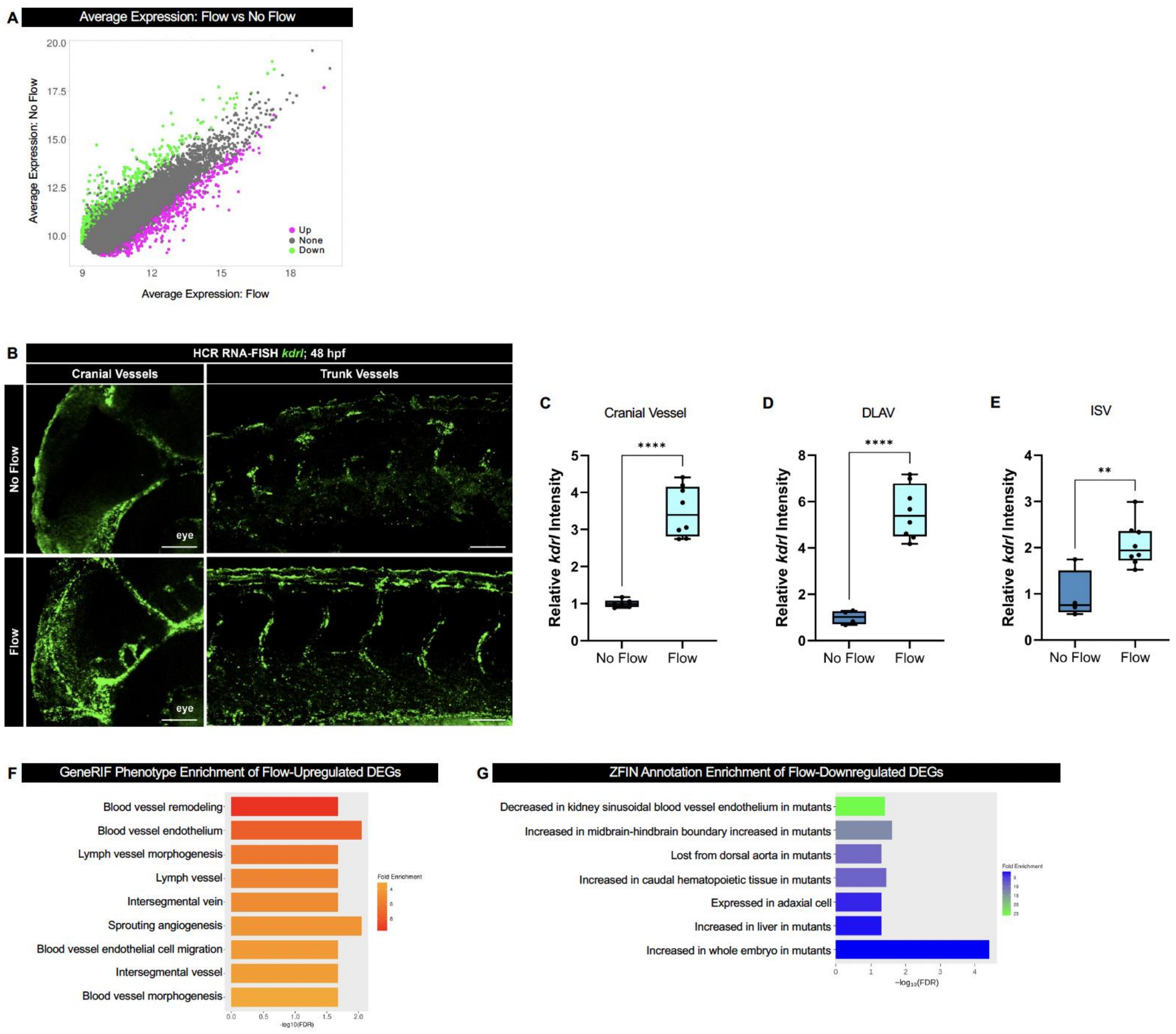
Additional analyses of the zebrafish TRAP-seq data and validation of endothelial *kdrl* expression. **(A)** Mean expression of each gene in flow (x-axis) and no flow (y-axis) zebrafish ECs at 48 hpf. Values are variance-stabilized expression (log2 scale). Magenta and green indicate upregulated (n=488) and downregulated (n=492) DEGs (|log2FC|≥0.585, FDR<0.05), and gray indicates non-significant genes. **(B)** Representative HCR RNA-FISH images of *kdrl* (green) in cranial and trunk vessels at 48 hpf in flow and no flow (20 mM BDM) embryos. Scale bar=50 µm. **(C-E)** Quantification of the relative *kdrl* HCR RNA-FISH intensity in cranial vessels (C; no flow, n=6; flow, n=8), the DLAV (D; no flow, n=4; flow, n=8), and ISVs (E; no flow, n=4; flow, n=8). HCR signal was normalized to the analyzed vessel area and expressed relative to the mean no flow value. **(F)** Enrichment analysis of flow-upregulated DEGs using GeneRIF phenotype annotations, which link genes to functional statements curated from published studies in NCBI Gene. **(G)** ZFIN annotation enrichment analysis of flow-downregulated DEGs. Term labels are defined as Figure 2E. In F and G, enrichment analysis was performed using iDEP with genes detected in the dataset as the background, and terms with FDR<0.05 are shown. Bar length represents -log10(FDR), and color indicates fold enrichment. Genes and enrichment results are listed in Supplementary Table 1C (F) and 1B (G). In C-E, each dot represents an individual zebrafish. Data are presented as box plots showing the median and interquartile range, with whiskers indicating the minimum and maximum. Statistical analyses were performed using unpaired Welch’s t-test (C and D) and unpaired Student’s t-test (E). *\*\**P<0.01*, ****P*<0.0001. DA, dorsal aorta; DLAV, dorsal longitudinal anastomotic vessel; ISV, intersegmental vessel

**Figure S3.**
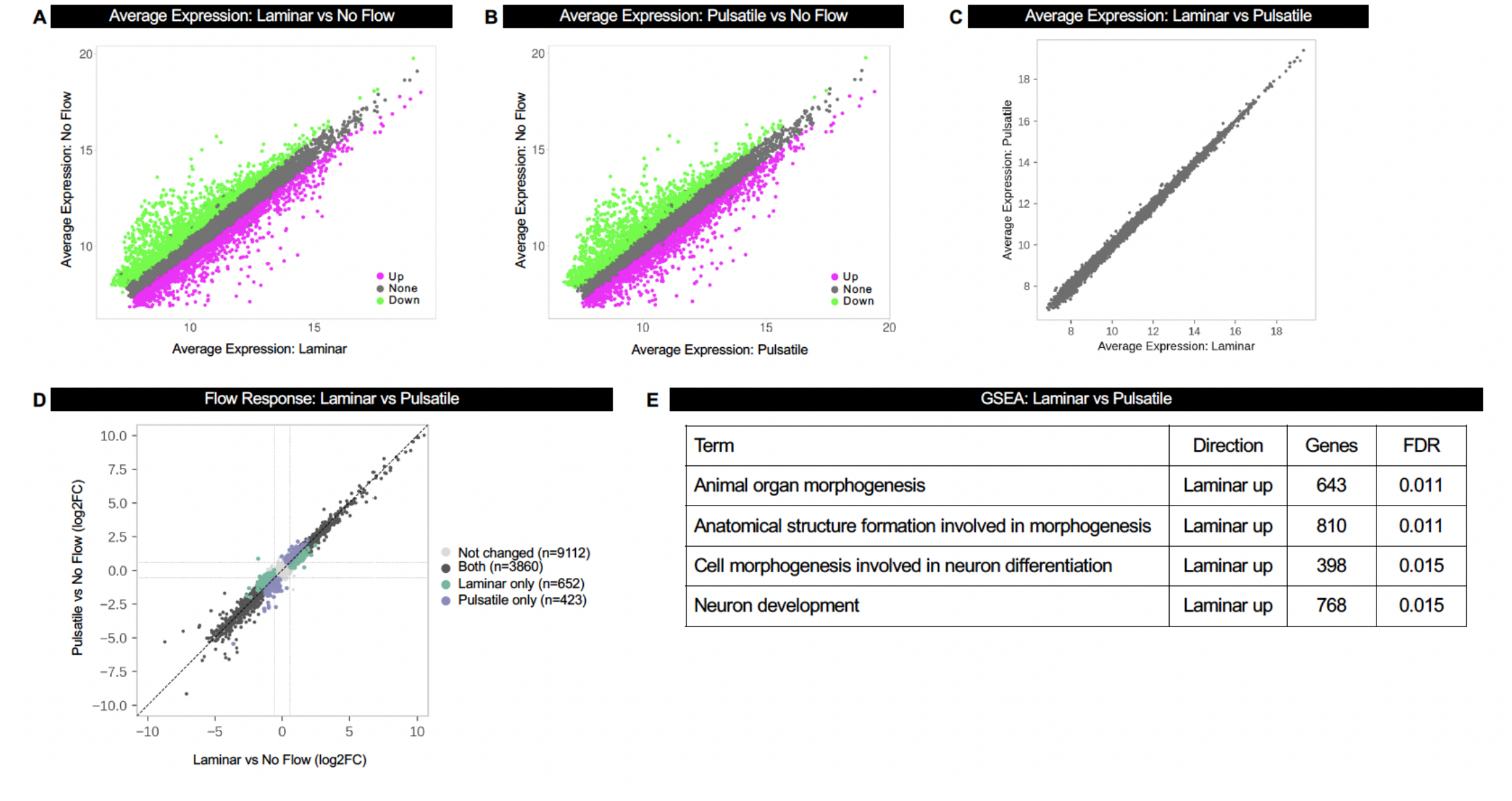
Comparison of laminar and pulsatile flow responses in HUVECs. **(A-C)** Mean expression of each gene in laminar flow (x-axis) vs no flow (y-axis) (A), pulsatile flow (x-axis) vs no flow (y-axis) (B), and laminar (x-axis) vs pulsatile flow (y-axis) (C). Values are variance-stabilized expression (log2 scale). In A and B, magenta and green indicate upregulated (A, n=2215; B, n=2082) and downregulated (A, n=2297; B, n=2201) DEGs (|log2FC|≥0.585 and FDR<0.05) relative to no flow, and gray indicates non-significant genes. No genes were differentially expressed between laminar and pulsatile flow (C; Pearson *r*=0.998). **(D)** Log2FC (vs no flow) of each gene in laminar (x-axis) and pulsatile (y-axis) flow. Colors indicate genes differentially expressed in both conditions, only under laminar flow or only under pulsatile flow, corresponding to the Venn diagrams in Figure 3E-F, and light gray indicates genes not changed in either condition. The dashed line indicates identity (equal log2FC in both conditions), and dotted lines mark |log2FC|=0.585 cutoffs. Pearson *r*=0.977. **(E)** Pre-ranked GSEA of the direct laminar vs pulsatile comparison (iDEP, fgsea; GOBP). Genes were ranked by log2FC, and terms with FDR<0.05 are shown. “Laminar up” indicates terms enriched among genes expressed at higher levels under laminar flow. Genes: number of genes in each term detected in the dataset.

**Figure S4.**
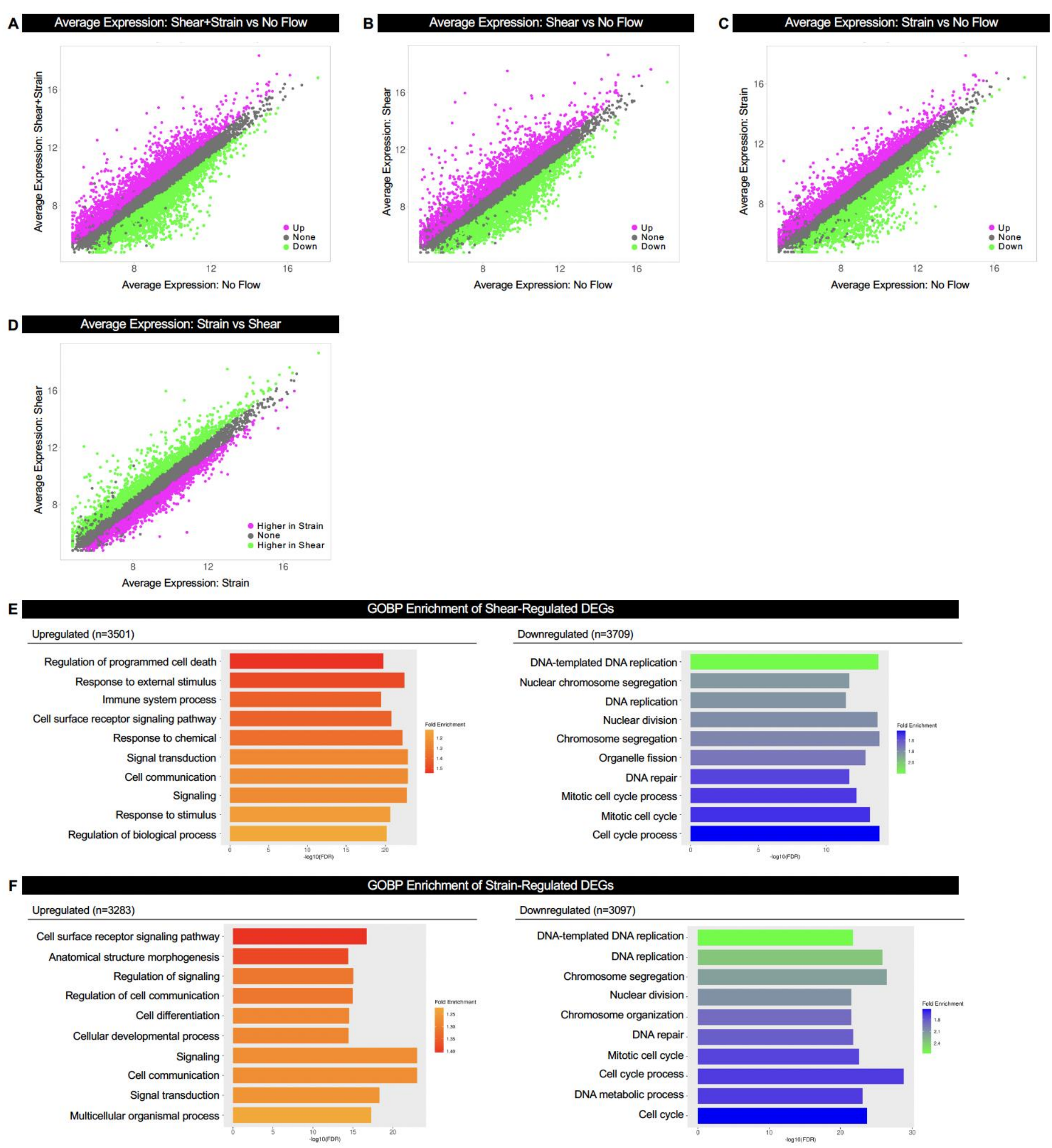
Additional analyses of HUVEC responses to shear, strain, and shear+strain. **(A-C)** Mean expression of each gene under shear+strain (A), shear (B), and strain (C) (y-axis) vs no flow (x-axis). Magenta and green indicate upregulated and downregulated DEGs (|log2FC|≥0.585 and FDR<0.05) relative to no flow, and gray indicates non-significant genes. **(D)** Mean expression of each gene under strain (x-axis) vs shear stress (y-axis). Magenta and green indicate genes expressed at higher levels under strain (n=2624) and shear stress (n=2475), respectively (|log2FC|≥0.585 and FDR<0.05), and gray indicates non-significant genes. In A-D, values are variance-stabilized expression (log2 scale). **(E-F)** GOBP enrichment analysis of DEGs regulated by shear stress (E) and strain (F), each vs no flow (left, upregulated; right, downregulated). Enrichment analysis was performed using iDEP with genes detected in the dataset as the background, and the 10 terms with the lowest FDR are shown and listed in Supplementary Table 3B (E) and 3C (F). Bar length represents -log10(FDR), and color indicates fold enrichment.

**Figure S5.**
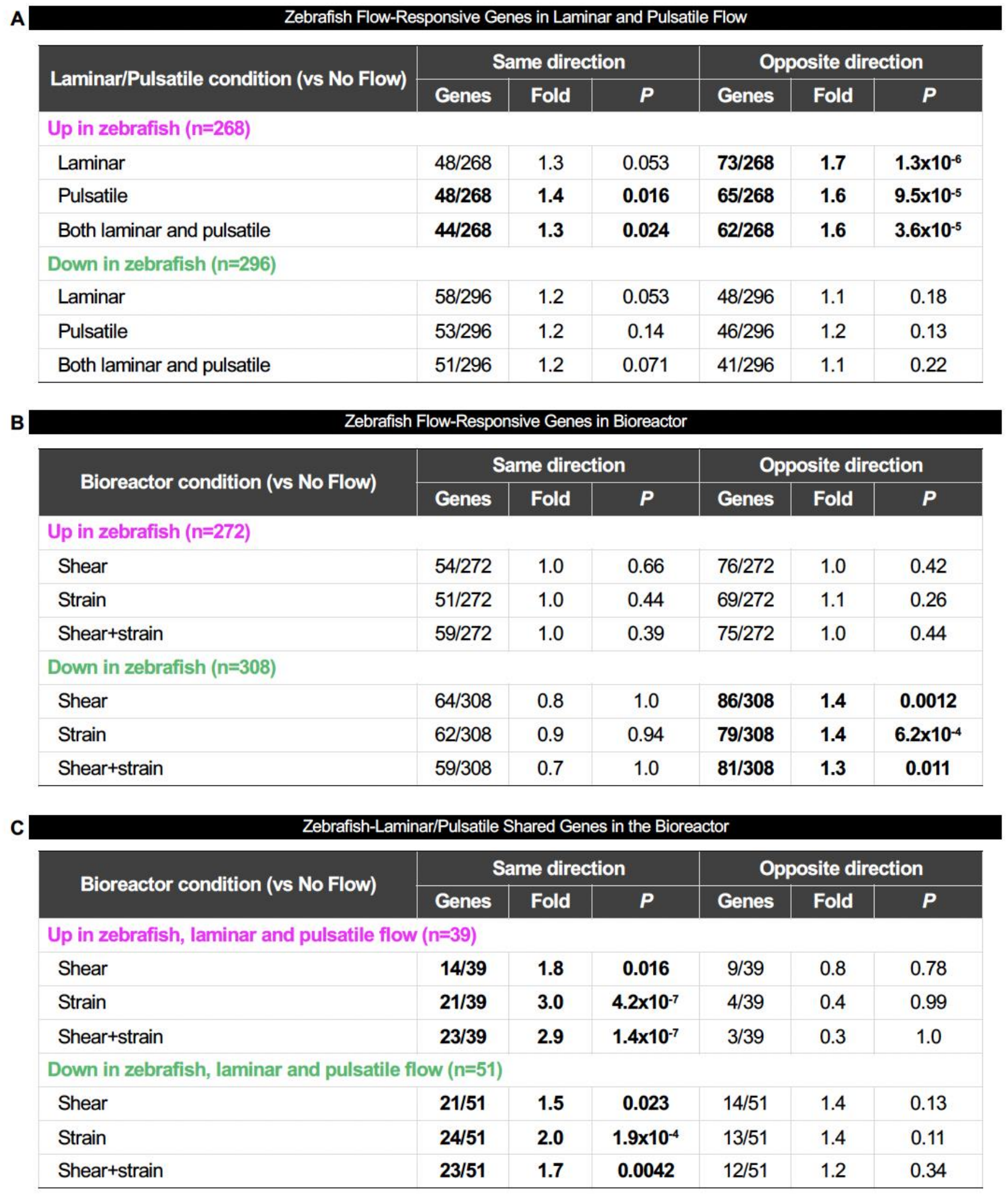
Directional overlap tests for flow-responsive genes. **(A)** Overlap between zebrafish flow-responsive genes and HUVEC DEGs under laminar flow, pulsatile flow, or both in the flow chamber, each vs no flow. **(B)** Overlap between zebrafish flow-responsive genes and HUVEC DEGs under shear, strain, and shear+strain in the bioreactor, each vs no flow. **(C)** Overlap between zebrafish-laminar/pulsatile shared genes (genes changed in the same direction in zebrafish and under both laminar and pulsatile flow) and HUVEC DEGs under shear stress, strain, and shear+strain. DEGs were defined as |log2FC|≥0.585 and FDR<0.05, and zebrafish DEGs were mapped to human orthologs. Same and opposite directions are relative to the direction of change in zebrafish (A-B) or in the zebrafish-laminar/pulsatile shared genes (C). Fold indicates observed/expected overlap, and *P* values were calculated by one-sided hypergeometric test. Tests were restricted to genes detected in both compared datasets; therefore, the numbers of genes (n) differ from those shown in the Venn diagrams in Figure 5. Background: n=8062 (A), 8279 (B), and 7975 (C). Bold values indicate overlaps with *P*<0.05.

**Figure S6.**
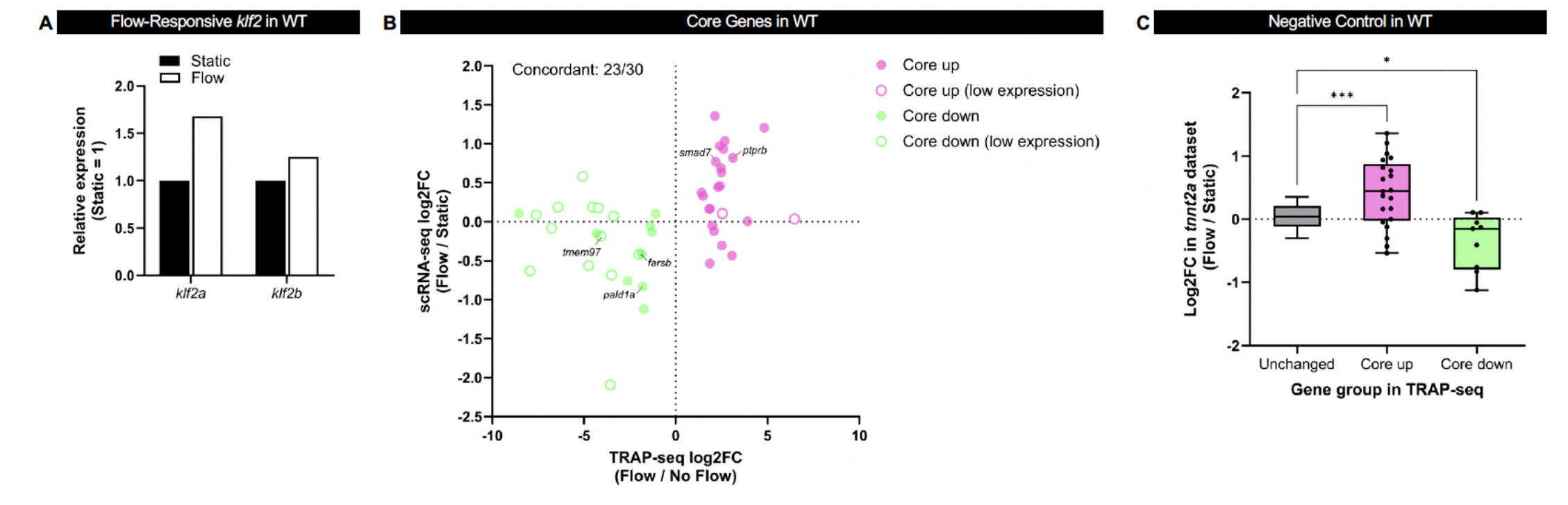
Most conserved flow-responsive core genes are regulated in the same direction in an independent *tnnt2a* morphant dataset. Reanalysis of published scRNA-seq data (GSE275308) from 2 dpf WT zebrafish embryos injected with control (flow) or *tnnt2a* (static) morpholino^62^. Positive log2FC indicates higher expression in ECs under flow than under static conditions. **(A)** Relative expression of *klf2a* and *klf2b* in pseudobulk ECs (static = 1). **(B)** Log2FC (flow/static) of zebrafish orthologs of the conserved flow-responsive core genes in WT ECs, plotted against TRAP-seq log2FC (flow/no flow; this study). Each point represents one gene. Magenta and green indicate core upregulated and downregulated genes, respectively. Filled circles indicate expressed genes (mean EC CPM≥10), and open circles indicate genes with low expression. Genes validated by qRT-PCR are labeled. “Concordant” indicates the number of expressed core genes that changed in the same direction as in TRAP-seq (*P*=0.003, one-sided binomial test). *g0s2* was not detected in ECs and is not shown. Dotted lines indicate zero. **(C)** Log2FC (flow/ static) in WT ECs of genes unchanged in TRAP-seq (FDR>0.05 and |log2FC|<0.3; and mean EC CPM≥10; n=1831) and of expressed core upregulated (n=21) and downregulated (n=9) genes. Boxes show the median and interquartile range; whiskers show the 10^th^-90^th^ percentiles for unchanged genes and the minimum and maximum for core genes. Each dot represents one core gene; unchanged genes are summarized by the box and whiskers. Kruskal-Wallis test with Dunn’s multiple comparisons test vs unchanged genes; *\*P*<0.05*, ***P*<0.001.

**Figure S7.**
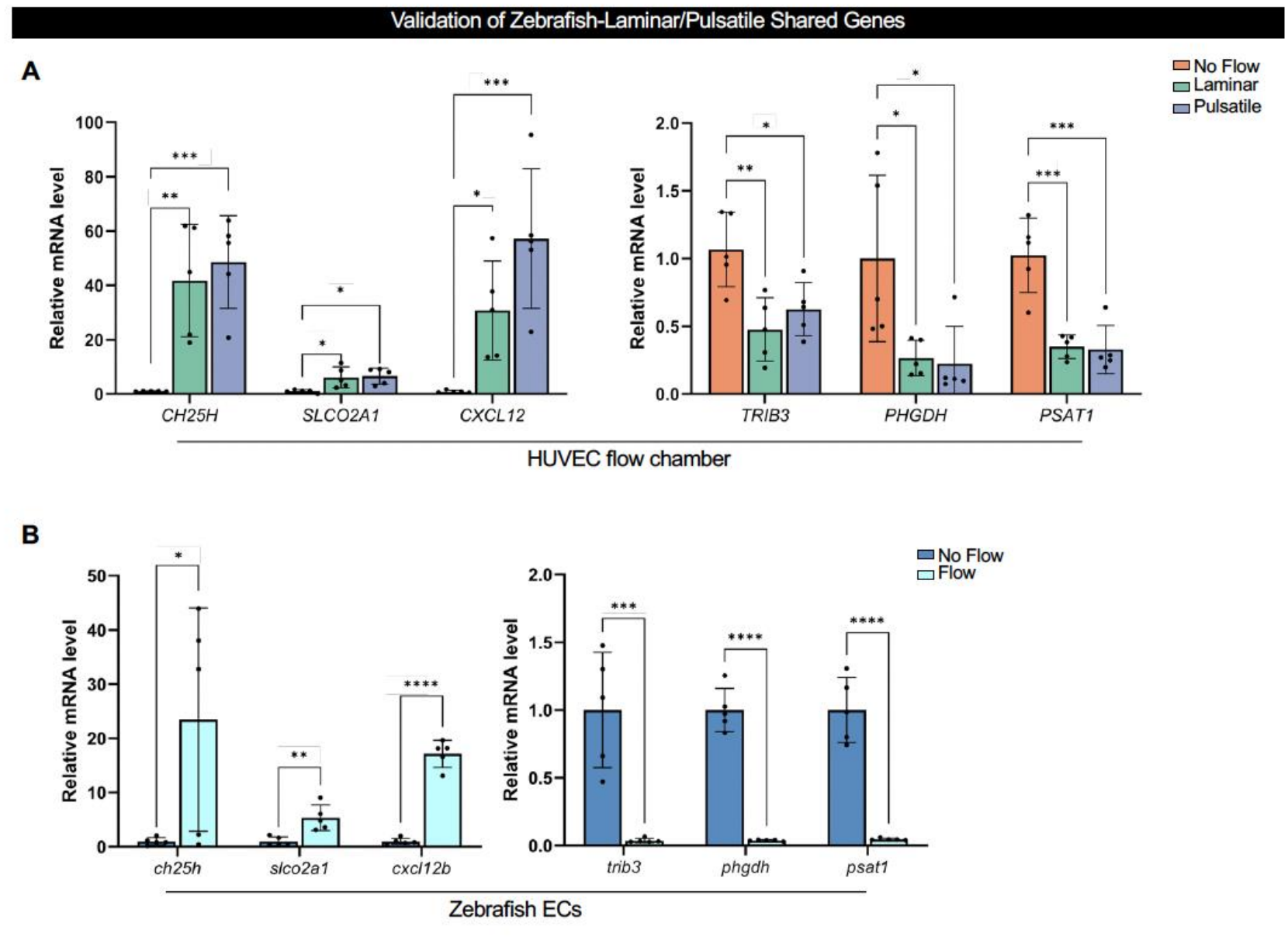
Zebrafish-laminar/pulsatile shared genes are regulated in the same direction in HUVECs and zebrafish ECs. **(A)** Relative mRNA transcript expression levels (normalized to *GAPDH*) of selected zebrafish-laminar/pulsatile shared genes in HUVECs exposed to no flow, laminar, or pulsatile flow for 24 hours in the flow chamber, as measured by qRT-PCR (n=5 independent experiments per condition). Upregulated genes (left; *CH25H, SLCO2A1, CXCL12*) and downregulated genes (right; *TRIB3, PHGDH*, *PSAT1*) genes are shown. **(B)** Relative mRNA transcript expression levels (normalized to *rpl19*) of selected zebrafish-laminar/pulsatile shared genes in zebrafish ECs isolated by TRAP protocol under flow and BDM-treated no flow conditions at 48 hpf, as measured by qRT-PCR (n=5 independent experiments per condition). Upregulated (left; *ch25h, slco2a1, cxcl12b*) and downregulated genes (right; *trib3, phgdh*, *psat1*) gene are shown. Data are presented as mean±SD. Statistical analyses were performed using one-way ANOVA with Dunnett’s multiple comparisons test (A), and unpaired t test (B). *\*P*<0.05*, **P*<0.01*, ***P*<0.001, *\*\*\*\*P*<0.0001.

## Notes

### Competing Interest Statement

The authors have declared no competing interest.

